# Endoplasmic reticulum-targeted Gi-opsin enables subcellular optogenetic control and provides insights into GPCR trafficking and activity

**DOI:** 10.64898/2026.12.28.777145

**Authors:** Chathuri Rajarathna, Sithurandi Ubeysinghe, Waruna Thotamune, Hannah Brandon, Brendan Jones, Diarmuid Reisbig, Ajith Karunarathne

## Abstract

Endomembrane (EM)-bound G protein-coupled receptors (GPCRs) have recently attracted attention due to their potential pathogenicity. However, the molecular determinants that allow only some of these GPCRs to become signaling-competent remain unclear. We explored this by systematically engineering human blue cone opsin (OPN1SW) to promote its interaction with the COPI vesicular trafficking machinery, thereby promoting maturation and ER retention of the functional receptor, which we named “endoBlue”. Although the subpopulation of wild-type OPN1SW observed at the ERs is signaling-incompetent, endoBlue is functional and possesses reversible spatiotemporal optical controllability exclusively in the ER and sub-ER locations. We also show that ER-localized endoBlue controls signaling downstream of G proteins at the ER in a blue-light and retinal-dependent manner. Given that specific GPCRs exhibit EM-restricted or EM-PM distributions in certain cell types, and only a subgroup likely has signaling competency, endoBlue will help uncover the broader regulation and significance of GPCR signaling at the EMs.

## Introduction

GPCRs are critical cell-surface receptors that constitute the largest family of transmembrane (TM) proteins in humans and transduce diverse extracellular signals, such as hormones, neurotransmitters, immune responses, and sensory stimuli, into intracellular responses. In the human genome, over 800 GPCRs are annotated, and the functional roles of many remain to be characterized (*1*). These receptors are implicated in a wide range of diseases, including cancer (*2*), cardiovascular disease (*3*), central nervous system disorders (*4*), diabetes (*5*), and many others (*6*). Thus, GPCRs are the primary targets of drug design, accounting for about 40% of the global drug market, with 475 drugs targeting 108 distinct GPCRs (*7, 8*). For many years, GPCRs have been viewed as initiating signaling primarily from the PM (*9*). However, recent evidence has changed this perception, as EM GPCRs, including those on endosomes, control unique physiological and pathological functions, including heart failure and addiction (*10–12*). EM GPCRs are found on membranes of various organelles, including the ER(*13*), Golgi apparatus(*14*), endosomes (*15*), and, in some cases, the nucleus (*16*) and mitochondria (*17*). These EM-resident GPCRs can generate spatially restricted signaling outputs upon interacting with either cell-penetrating ligands entering via active transport or passive diffusion, or ligands produced within intracellular compartments (*18*). EM GPCR-mediated activation of G-proteins in proximity to vital organelles, such as mitochondria and the nucleus, may therefore contribute to compartmentalized signaling and a wide range of localized cellular functions, including protein trafficking and processing, organelle homeostasis, and even transcription (*19, 20*). Studies have shown that the ER and Golgi apparatus are the resident places for various downstream signaling effectors in GPCR pathways, such as small GTPases including Ras, Rho, Rab, and Arf (*21*).

GPCR localization in a cell is crucial since it determines the feasibility, intensity, timing, and specificity of resultant signaling (*22*). The final destination of newly synthesized proteins from the ER is dictated by molecular recognition of export, retrieval, and retention sequences embedded in GPCRs during trafficking (*23*). The N-terminus and C-terminus of a GPCR comprise specific signaling motifs, or “postal codes,” that govern its destination. Several GPCRs, such as rhodopsin, vasopressin 2, dopamine 1, adenosine 1, α2B-adrenergic (α2B-AR), angiotensin II type 1, melanin-concentrating hormone receptor 1, and luteinizing hormone/choriogonadotropin receptors, require a C-terminal ER export motif for packaging and transport out of the ER (*24*). The role of N-terminal signaling motifs in trafficking has been identified in receptors such as α2-AR and α2B-AR (*25*). The forward (anterograde) trafficking of protein-cargo-bearing vesicles is primarily mediated via coat protein complex II (COPII) (*26, 27*). Inhibition of COPII-mediated trafficking of GPCRs likely restricts localization to the EM; however, this may perturb complete receptor maturation due to the lack of essential post-translational modifications (PTMs) or other Golgi-mediated maturation steps.

To investigate the retrograde trafficking of a mature GPCR to the ER, we examined the trafficking machinery of ER-resident proteins. The cytoplasmic tails of various TM-ER protein families often contain a consensus ER retention signal, also called an ER retention motif (*28*). For instance, many type I TM proteins and luminal proteins consist of C-terminal ER retention motifs such as Lys-Asp-Glu-Leu (KDEL), di-Arg (RRXX), and di-Lys (KKXX or KXKXX, where X is any amino acid) (*29, 30*). These motifs are essential for intracellular protein trafficking, localization, and the integrity of cellular functions. Proteins with a C-terminal KDEL signaling motif are recognized by the KDEL receptor, which causes the retrieval of proteins from the Golgi complex to the ER (*31*). The molecular recognition of proteins bearing the C-terminal di-Lys motif is governed by the subunits of the coat protein complex I (COPI), which cause budding of COPI-protein cargo vesicles for Golgi-to-ER retrieval (*32*). In vivo studies have demonstrated that retrograde transport of di-Lys motif-containing type I membrane proteins in mammalian cells and yeast is due to direct interaction with COPI (*33, 34*). A mutational analysis revealed that the relative position of Lys at the C-terminus of the protein is crucial and cannot be replaced with other positively charged amino acids, such as Arg or His (*28*). We hypothesize that targeted expression of a signaling-proficient GPCR in the ER can be achieved by fusing signal or retention sequences to the protein, thereby directing it selectively to the ER and bypassing normal cellular trafficking to the PM (*35*). In theory, selectively modifying the N-terminus and incorporating a potent C-terminal retention motif can direct GPCRs to the ER.

In this study, we first demonstrate the significance of EM GPCRs by demonstrating the distinct kinetics, duration, and persistence of activation of PM- and EM-resident α2-ARs. Subsequently, using human OPN1SW, a G_i_-coupled blue-light-sensitive cone opsin, as a template, we systematically engineered “endoBlue”, an ER-localized optogenetic GPCR via an iterative approach that leveraged the cellular protein trafficking mechanisms. With its ability to instantly reach the active conformation upon exposure to blue light within diffraction-limited subcellular regions, endoBlue not only provides unprecedented spatial and temporal control over the EM exclusivity of GPCR function but also sheds light on the broader EM GPCR landscape.

## Results

### Challenges in probing Gi-coupled GPCR activation at the ER and Golgi

Recent studies show that GPCR signaling begins not only at the PM but also significantly from EMs. Because EMs constitute most of the total cellular membrane surface area, even minor receptor activity in these compartments, which are in proximity to vital organelles such as the nucleus and mitochondria, could have a substantial signaling impact. Therefore, we first examined the temporal activity of a G_i_-coupled receptor, α2-AR, at the EM and compared it with its PM counterpart in HeLa cells coexpressing Venus-miniGsi, a conformational biosensor that binds active G_i_-coupled GPCRs. HeLa cells exhibit two main subsets of α2-AR: exclusively PM-localized (PM-cells) (Supplementary Fig.1a, cell images) and both PM- and EM-localized (PM-EM cells) (Supplementary Fig.1b, cell images) (*36*). Upon exposure to 10 µM norepinephrine (NE) in PM-cells, Venus-miniGsi rapidly translocated from the cytosol to the PM. In PM-EM cells, Venus-miniGsi showed a clear biphasic response: a rapid PM recruitment phase similar to that in PM-cells, followed by delayed accumulation on EMs that colocalized with the intracellular α2-AR pool (Supplementary Fig.1a, cell images, yellow arrow). Co-expression with the Golgi marker GalT-DsRed confirmed that a major fraction of the EM GPCR activity is localized to the Golgi apparatus (Supplementary Fig.2a, yellow arrows). These data indicate that α2-AR can generate spatially distinct GPCR activation regimes from the PM and EMs within the same cell, and at this stage, it is difficult to resolve and identify EM-exclusive signaling from PM. The large kinetic differences between PM- and EM-bound α2-AR activation (Supplementary Fig.1c) are consistent with the rate-limiting NE uptake mechanisms through monoamine transporters (*37, 38*).

We next examined ligand permeability kinetics into HeLa cells by measuring receptor activation at EMs, using a perfusion strategy that abruptly terminates PM signaling by removing the extracellular ligand via washing. Here, we first exposed cells to the ligand (NE) in 1mL of culture media for defined periods X (X = 1, 3, 6, 15, or 30 min), followed by rapid perfusion washing with ∼50 mL of HBSS (Hank’s balanced salt solution) to remove external ligand (Fig. 1a). Using time-lapse images, we quantified the fluorescence ratio of the sensor between the EM region indicated by EM α2AR-CFP and the cytosol (F_EM_/F_Cyto_- Fig. 1b). Short exposure to the ligand produced minimal EM receptor pool activation. For instance, after 3 min of NE, Venus-miniGsi recruitment to EMs was undetectable (Fig. 1a, +NE panel—Before Wash @ 3 min). Washing caused PM-bound Venus-miniGsi dissociation, indicating efficient removal of the extracellular ligand and rapid deactivation of the PM receptor pool (Fig. 1a, Wash @ 3 min). After 6 minutes of NE incubation, a modest increase in EM sensor recruitment was observed before washing, and a minor increase in EM-associated sensor accumulation was observed after washing (Fig. 1a, +NE panel—Before Wash @ 6 min), indicating gradual ligand entry into cells.

**Figure 1.**
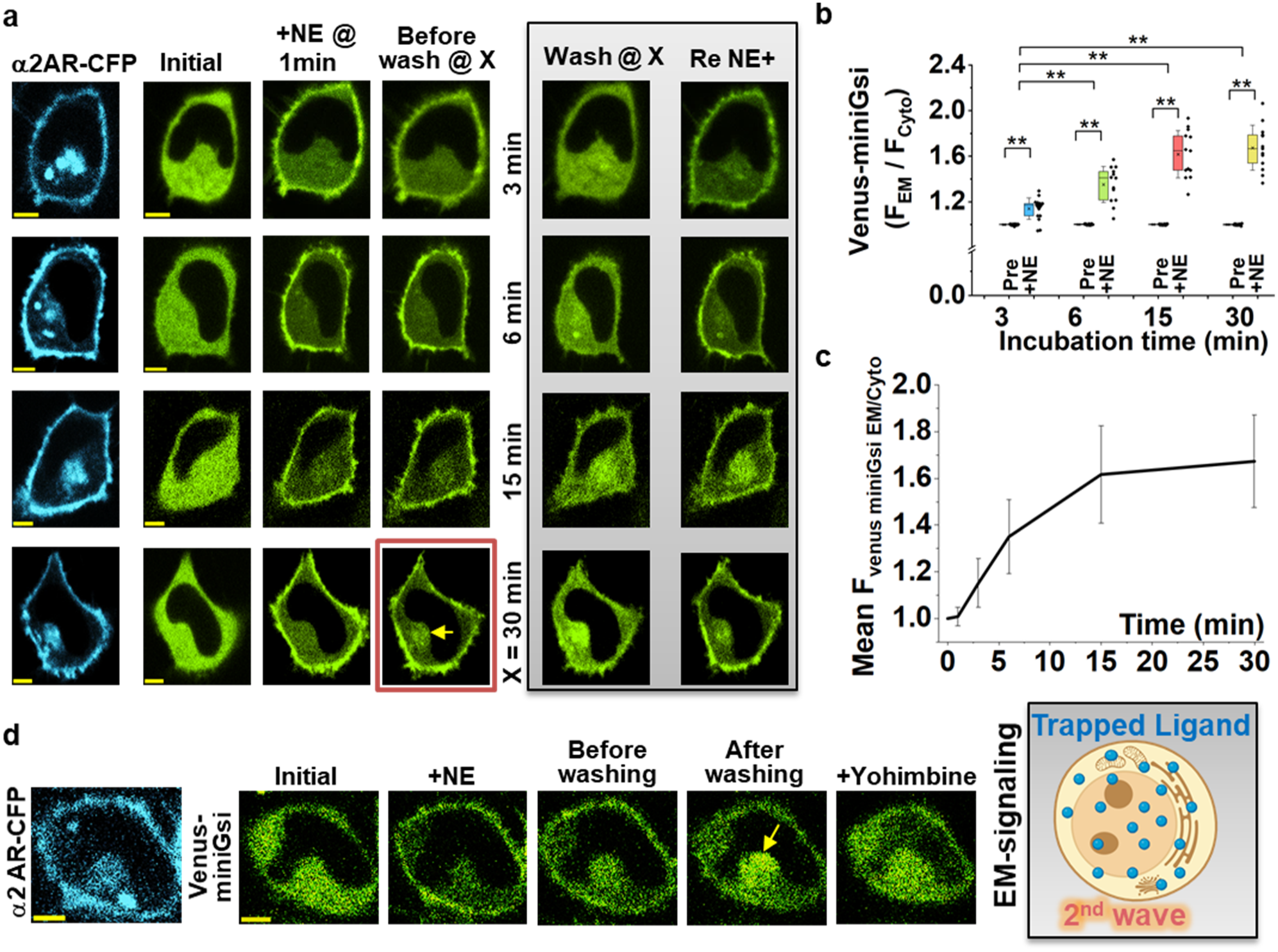
Cell-penetrating ligands likely deliver unique signaling through functional endomembrane (EM) GPCRs. **a** HeLa cells expressing α2AR-CFP and Venus-miniGsi show that NE exposure duration and receptor activation follow saturating kinetics. Images show miniGsi distribution before NE, 1 min and X min (x=1, 3, 6, 15, and 30 min) after NE exposure, before wash, post-wash, and after the second NE stimulation. Here, short exposures (3–6 min) activate PM receptors with minimal effects on the EM pool, whereas longer exposures (15–30 min) produce significant, persistent EM-bound receptor activity that becomes especially apparent after washing, which deactivates PM GPCRs. Upon a second NE stimulation, cells with longer initial incubation periods exhibit both PM reactivation and a persistent EM-localized sensor representing the active α2AR pool. **b** The plot shows a time-dependent increase in EM/Cyto Venus fluorescence that reaches a steady state after 15 min, indicating EM receptor activation. Individual data: 3 min: 1.14 ± 0.09 (N=17), 6 min: 1.35 ± 0.16 (N=13), 15 min: 1.62 ± 0.06 (N=13), 30 min: 1.67 ± 0.20 (N=13) (Supplementary Table 1). **c** The plot shows the mean fluorescence ratios, which increase sharply and plateau after ∼30 min (T1/2 = 349 s; n = 55) (Supplementary Tables 2-8). **d** In a similar experiment to **b**, the cells were exposed to the membrane-permeable α2AR antagonist yohimbine (50 μM) after washing (at 30 min), in place of the second exposure to NE. Yohimbine induced the release of the endomembrane-accumulated sensor. This confirmed that prolonged EM α2AR activation was due to NE accumulation (cartoon) within the cells (N=30). Data are mean ± SD from ≥3 experiments; statistics via one-way ANOVA with Tukey comparisons (**P < 0.05). Scale bar, 5 μm.

In contrast, 15 and 30 minutes of NE exposure produced pronounced accumulation of the sensor at EMs, which further intensified after external ligand removal (Fig. 1a and b-F_EM_/F_Cyto_ whisker box plot). These data indicated that signaling from EM-bound receptors extended in the absence of the extracellular signal. After washout, substantial additional sensor recruitment to EM-bound α2-ARs was observed, indicating insufficient sensor availability for activated α2-ARs on EM when PM receptors are fully activated. Nonlinear Curve Fitting (Hill1) exhibited a time-dependent increase in F_EM_/F_cyto_ with T_½_ ∼350 s (Fig. 1c). To validate that EM sensor recruitment is due to prolonged EM receptor activation rather than irreversible biosensor trapping, we subsequently exposed cells to 50 µM Yohimbine, a cell-permeable α2-AR antagonist (Fig. 1d). Upon receptor deactivation with Yohimbine, the EM-recruited sensor dissociated from the EM, supporting our interpretation (Fig. 1d, cell images). We also tested the longevity of the active receptor pool using continuous imaging or imaging 2 hours after NE washout. Cells showed persistent sensor accumulation at the EM, indicating sustained activity of the EM receptor pool long after extracellular signal disappearance (Supplementary Fig.2a, cell images, and Supplementary Fig.2b kymograph of the cell cross-section). For Gs-coupled GPCRs, the active EM pool can be detected using pharmacological methods (*39, 40*). No equivalent approach has been described for Gi-coupled GPCRs to eliminate PM signaling contamination and achieve temporal control of EM GPCR activity. To overcome this, we engineered a Gi-coupled light-sensitive GPCR from our eye, OPN1SW, by recruiting components of the GPCR trafficking machinery to trap a functional GPCR in the ER, allowing exclusive activation with subsecond temporal and micrometer spatial resolution at the single-cell level.

### Engineering an opsin to be functional at the ER

Recent structural studies of human cone opsins, which examined their dark and active-state structures, have enhanced our understanding of their spectral, photochemical, and signaling properties, including their activation upon light-induced isomerization of the bound 11-*cis*-retinylidene protonated Schiff base to the all-*trans* form (Supplementary Fig.3a) (*41–43*). These investigations revealed unique structural features such as lateral chromophore entry to rapidly regenerate cone opsins (*42*) and the OPN1SW-specific ^84^C-^296^C disulfide bond that stabilizes its blue-light-sensing conformation (*43*). Also, the lack of conserved D^80^G in TM 2.5, in addition to rapid retinal hydrolysis upon water entry to the cavity as a result of TM6 and 7 movement in all cone opsins (*41–43*), appears to drive an even more rapid return of OPN1SW to the inactive conformation, limiting its active-state lifetime to the low millisecond range (*44*). We previously used OPN1SW to optically control subcellular G_i/o_ signaling with blue light, especially because the resultant signaling can be probed with sensors at wavelengths longer than 500 nm without the opsin activation (Supplementary Fig.3b) (*45–49*).

The kinetics of OPN1SW activation in HeLa cells at blue-light onset and activity reversal upon blue-light termination can be elucidated in cells expressing OPN1SW and the miniGsi sensor, incubated with 11-*cis*-retinal (1 µM) (Supplementary Fig.3a, Plot I for whole-cell activation). Since OPN1SW resists activation by red wavelengths, imaging mCherry to probe the sensor does not perturb the opsin activity. Sensor recruitment to the PM (or reverse) indicates the active and inactive conformational states of OPN1SW upon ON and OFF 445 nm blue-light illumination. For sub-PM opsin activation, we employed a diffraction-limited blue-light stimulus (Photoactivation-PA on a line) at 30 s after commencing mCherry sensor imaging for 30 s at 60 Hz, which induced a localized accumulation of the sensor at the PA-adjacent PM site (Side 1 PA, 40 pulses) in the same cell used as above. Switching blue light PA to the opposite side (Side 2 PA, 36 pulses) also shifted the location of the active receptor pool (Fig. 3a, Plot II for subcellular activation). Similar to α2-AR, upon expression, WT OPN1SW also shows both primarily PM and PM-EM receptor distributions. We therefore examined whether the OPN1SW pool in EMs of PM-EM cells could be selectively activated using blue-light illumination (Supplementary Fig.3c, Yellow arrow). Even after prolonged exposure to blue light (>15 min), the EM pool showed no detectable accumulation of the sensor, which distinguishes OPN1SW from other receptors, such as α2-AR (Fig. 1a) and β1-AR (*50*). This result suggested that the intracellular pool of WT OPN1SW is largely non-activatable. Because retinal can rapidly enter intracellular compartments, limited chromophore availability could not explain its inactivity in the EM receptor pool (*51*). Therefore, we favored an explanation involving GPCR maturation and trafficking: intracellular OPN1SW observed at EMs upon expression is neither mature nor signaling-competent until it acquires full maturation as it progresses through the secretory pathway (outlined in 2.2.1), eventually reaching the PM (*52, 53*). Given its short-lived active state and precise, on-demand spatial and temporal optical controllability, we envisioned OPN1SW as an ideal candidate for engineering an ER-bound functional opsin.

#### Identification of Anterograde Trafficking of Opsin from ER to Golgi

The eukaryotic protein trafficking system consists of two COP complexes: COPII, which mediates the selective export of newly synthesized proteins from the ER, and COPI, which mediates retrograde transport from the *cis*-Golgi complex to the ER (*54*). Forward trafficking of newly synthesized GPCRs from the ER also involves COPII-coated vesicles that utilize embedded destination signals (signaling motifs) in the protein. The anterograde export from the ER via the Sec24p–Sec23p COPII subcomplex requires recognition of acidic and diacidic motifs, typically EXE or DXE, in the cargo protein (*55, 56*). Retrograde transport depends on di-Lys (KKXX or KXKXX) motifs that engage the COPI complex (*57, 58*). The COPI complex is composed of heptameric coatomers: α-, β-, β9-, γ-, δ-, ε-, and ζ-COP, a small GTPase, and ARF (*59*). Each subunit contributes to the overall structure of COPI, vesicle formation, and transport of protein cargo from the Golgi to the ER.

We therefore hypothesized that di- or polyacidic motifs in the N- or C-termini of GPCRs may determine their subcellular distribution and could be exploited to retain OPN1SW at the EM. Sequence analysis of vertebrate short-wavelength sensitive opsin 1 (SWS1) revealed two likely evolutionarily conserved ER export signals: an N-terminal tri-glutamate cluster **^3^**EEE**^6^** and a C-terminal ***^322^***DESD***^325^*** sequence (Supplementary Fig.4a). We hypothesize that mutating di- or polyacidic motifs at the luminal N-terminus of GPCRs to non-acidic residues effectively prevents surface expression, thereby confining GPCR localization to the EM system. Because the N-terminus of a GPCR is located strictly within the lumen of the ER and Golgi apparatus, unlike the C-terminus, it cannot directly interact with the cytosolic COPII coat machinery. Instead, we propose that restricting GPCRs to EM compartments could result from the combined failure of three distinct molecular mechanisms. First, loss of cargo receptor transport due to removal of NT acidic residues, which eliminates the electrostatic charge needed for cargo receptor complex assembly (e.g., ERGIC-53) (*60*). Without this intermediary step connecting luminal cargo to the cytosolic coat, the GPCR cannot be packaged into COPII vesicles for exit. Second, the acidic motifs typically function as biochemical sensors that facilitate cargo receptor generation in the neutral ER and then release the receptor cargo into the more acidic Golgi. Neutralizing crucial acidic motifs may disrupt pH-sensing dynamics, leading to receptor trafficking failure or continuous trapping in a retrograde transport loop (*61*). Third, removing the significant negative charge alters the N-terminal hydration and structural stability. This potential localized misfolding may signal the protein to engage ER quality-control chaperones (such as BiP or Calnexin) and actively retain the GPCR at the ER (*62*).

To retain OPN1SW in the ER by mutating terminal acidic motifs (Fig. 2b), we first generated a C-terminal **^322^**DESD**^325^** to **^322^**AASA**^325^** mutation in WT OPN1SW (Fig. 2c and d), which significantly reduced the PM receptor distribution from ∼100% in the WT to 20 ± 5% (Fig. 2e-Plot). Deletion of ^2^S, as well as the first Glu (ΔE1) of the N-terminal **^3^**EEE**^6^** motif, did not induce a detectable receptor trafficking perturbation (Fig. 2c). Interestingly, mutating the N-terminal **^3^**EEE**^6^** to **^3^**AAA**^6^** resulted in most receptors localizing to ERs. We next examined the contribution of each ^3^EEE^6^ residue to trafficking; deletion of two Glu residues (ΔE2) resulted in all cells exhibiting only EM localization of the opsin (Fig. 2d). To compare the subcellular localization of each OPN1SW mutant, we performed dual-color imaging by coexpressing WT-OPN1SW-mTurquoise (mTq) (Fig. 2c and d). Interestingly, all EM-localized OPN1SW mutants showed no activity, as no Venus-miniGsi sensor recruitment occurred upon blue-light exposure (Supplementary Fig.4b), suggesting they may not have reached the required maturity. These data collectively indicate that the N-terminal and C-terminal acidic motifs are crucial determinants of OPN1SW ER exit. We therefore next examined whether COPI retrograde trafficking machinery could be exploited to selectively traffic and target functional OPN1SW to ERs.

**Figure 2.**
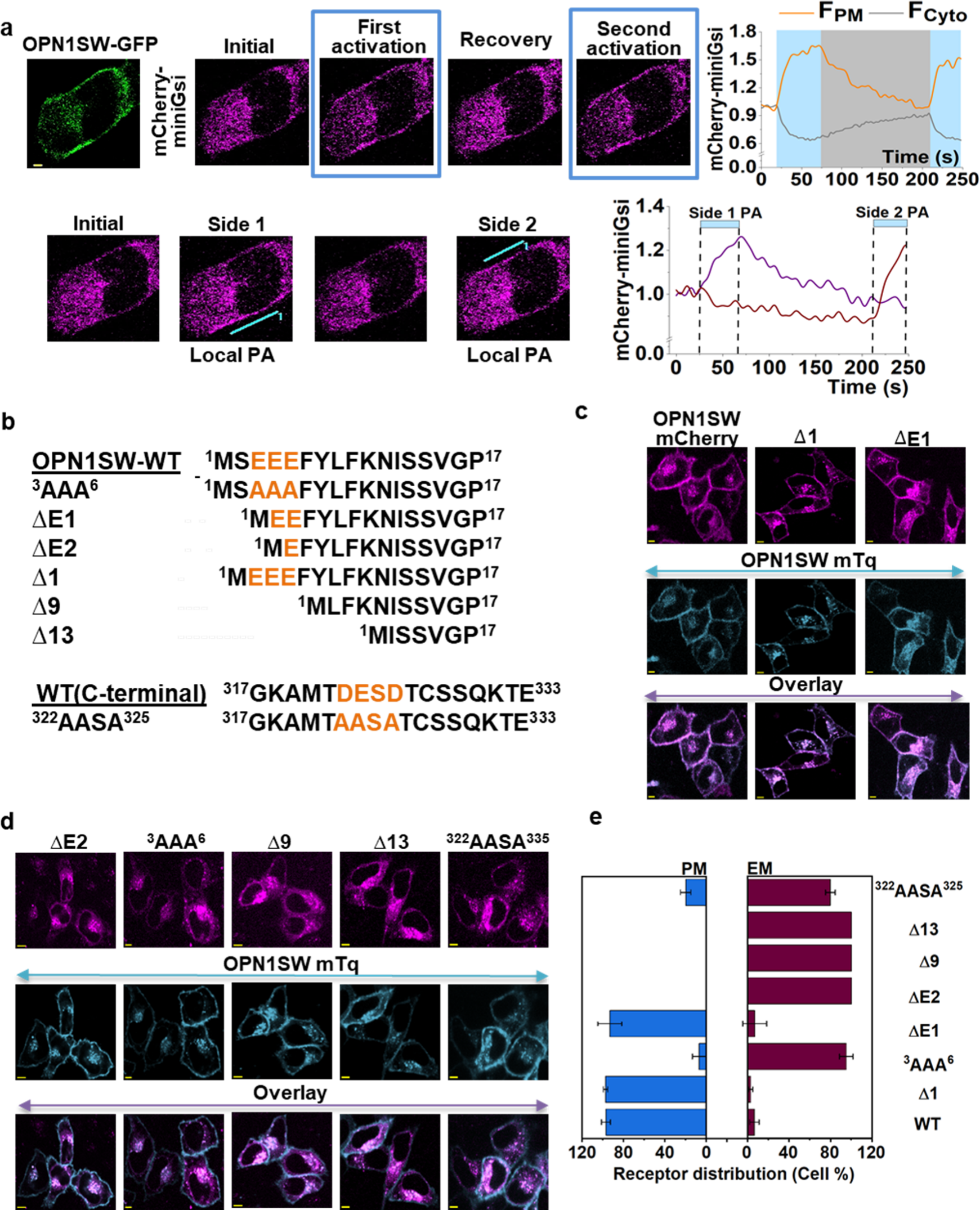
Reversible, localized OPN1SW signaling supports its candidacy for endomembrane targeting and the influence of its terminal acidic residues on trafficking and subcellular localization. **a** HeLa cells expressing OPN1SW-GFP and mCherry-miniGsi, incubated with 11-cis retinal, showed reversible activation of OPN1SW at the PM upon global blue-light exposure, measured by reversible recruitment of miniGsi to the PM. Activation was reversed when blue light was terminated. Bottom panel: blue-light exposure to a narrow, diffraction-limited area (blue lines) resulted in local activation of OPN1SW on that side of the cell (photoactivation, PA). The plot shows subcellular dynamic miniGsi recruitment upon sequential activation of sides 1 and 2 of the same cell. **b-e** Investigation of anterograde trafficking of OPN1SW by mutating or truncating terminal acidic motifs. **b** Sequences of mutant OPN1SW with highlighted modified residues are shown. **c** PM-localized and **d** EM-localized OPN1SW mutant distribution in HeLa cells compared to WT OPN1SW mTq from two-channel dual-color imaging. **e** The bidirectional plot shows the subcellular distribution of WT OPN1SW and its mutants in HeLa cells (PM: blue; EM: maroon). The corresponding multicellular images are given in Supplementary Fig. 4b. N ≥3 independent experiments. Removing N-terminal acidic residues (see AAA, ΔE1, ΔE2, Δ1) progressively shifts receptor localization toward EM, indicating that these residues contribute to OPN1SW anterograde trafficking. Longer N-terminal deletions (Δ9, Δ13) and the C-terminal DESD-to-AASA mutation also produced strong EM enrichment (AAA-n=45, ΔE1-n=51, ΔE2-n=48, Δ1-n=49, Δ9-n=50, Δ13-n=47, AASA-n=45). Scale bar, 5 µm.

#### Exploiting Signal Peptides for ER retention of signaling-competent opsin

Many ER- and Golgi-resident proteins utilize specific mechanisms, such as retrieval signals and retention motifs, to reach and remain in their designated subcellular compartments and avoid mislocalization (*63*). For example, the ER chaperone BiP/Kar2 employs the KDEL retrieval signal, which is recognized by the KDEL receptor on the ER, ensuring its retention in the ER (*64*). Therefore, we generated OPN1SW-mCherry-KDEL, which exhibited PM and EM distributions similar to WT (Supplementary Fig.5a). Unlike the wild-type EM pool, which showed no activity, OPN1SW-mCherry-KDEL activated upon blue-light exposure in a few EM microdomains in a fraction of cells, as indicated by granular Venus-miniGsi sensor recruitment after 445 nm illumination (Supplementary Fig.5a, Yellow arrow). Though minor, this was encouraging, as it indicated that EM opsins can be rendered functional. This data also suggested that, although many Golgi-processed opsin mutants reach the PM, a fraction was diverted to EM microdomains by the inserted KDEL signaling motif, creating the observed activatable population. This also explains why WT OPN1SW at EMs showed no detectable activity: Golgi processing likely triggers mature opsin exit and transport to the PM, with no functional opsin retained in the ER or Golgi.

To further promote retrograde trafficking of mature receptors from the Golgi to ER, we investigated Calreticulin, is an ER-resident Ca^2+^-binding protein with the C-terminal ER retrieval KDEL sequence, while it also possesses an N-terminal 17-amino-acid signal peptide (CalRP) that is known to direct the protein to the ER (*65*). When we inserted the CalRP peptide at the N-terminus to create CalRP-OPN1SW-mCherry-KDEL (Fig. 3a), the mutant distribution was similar to that of OPN1SW-mCherry-KDEL, but the proportion of cells with activatable opsins in EMs increased slightly. However, miniGsi recruitment remained minor and granular, and the cells also exhibited significant opsin activity at the PM. This functional receptor population was absent from endosomes, as verified by co-expression of the endosomal marker mTurquoise-Rab5a-7 (Supplementary Fig. 5b). Furthermore, removing the C-terminal KDEL from this CalRP version largely restored a WT-like distribution, indicating that CalRP alone is not effective in EM targeting of functional opsins (Supplementary Fig. 5c). To improve both receptor retention and the activity of the EM receptor pools, we sought more effective ER retention/retrograde trafficking motifs.

**Figure 3.**
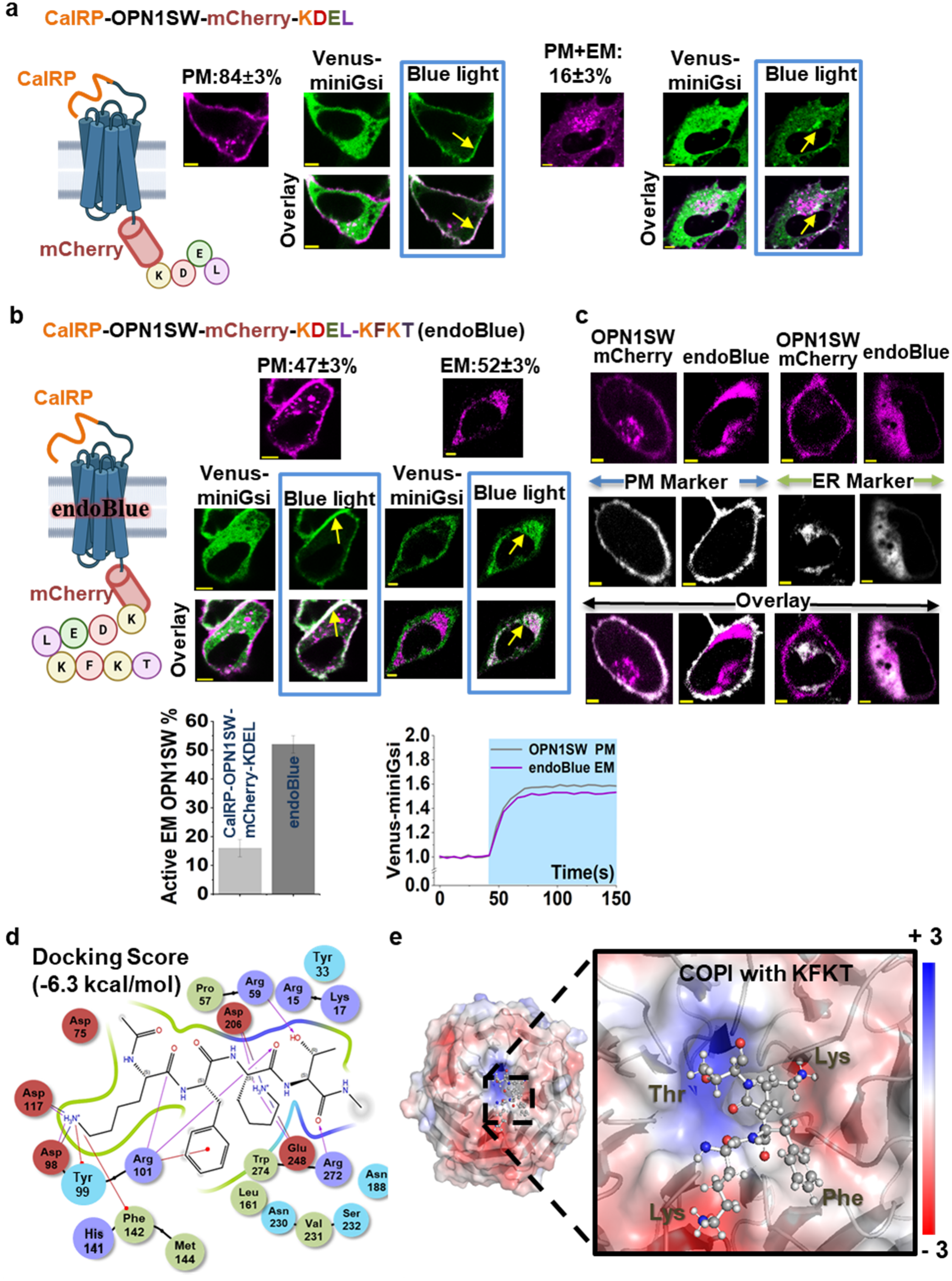
Embedding retrograde trafficking for ER retention of signaling-competent OPN1SW. **a** Subcellular distribution and signaling of CalRP-OPN1SW-mCh-KDEL in HeLa cells show primarily PM-localized (∼84%) functional opsin, as indicated by blue-light-induced Venus-miniGsi recruitment to the PM (brown arrows). Interestingly, in a minority of cells (left), this opsin shows less pronounced PM and prominent ER localization. Upon opsin activation, while PM-bound opsin recruited the sensor, only a few granular bodies in the ER population recruited the sensor (yellow arrows). **b** Most HeLa cells expressing CalRP-OPN1SW-mCh-KDEL-KFKT show dominant ER localization (∼52%). Blue-light exposure robustly recruits cytosolic Venus-miniGsi to the ER, demonstrating robust OPN1SW activation at the ER. The plot shows that opsin activation kinetics are similar at both locations (PM and ER). Together, the KDEL–KFKT motifs and the calreticulin N-terminus peptide (CalRP) fusion appear to confer this exclusive ER receptor localization; therefore, we renamed the receptor endoBlue. For each pair of **a** and **b**, images before and after blue-light exposure are shown with a receptor overlay. **c** PM marker (Lyn-mTq) and ER marker (CFP-KDEL) in HeLa cells expressing WT OP1SW and endoBlue show exclusive endoBlue localization to the ER, in contrast to WT. WT OPN1SW is primarily localized to the PM. **d** Two-dimensional interaction map of the KFKT-COPI complex. Hydrogen bonds (purple arrows directed toward electron donors), π–cation interactions (red lines), and salt bridges (blue–red gradient lines) are illustrated. Surrounding COPI residues in the pocket are shown as colored ovals (polar, blue; non-polar, green; positively charged, purple; negatively charged, red), illustrating a likely extensive bonding network between KFKT and COPI. **e** The modeled COPI recognition of the KFKT motif. The electrostatic surface potential of COPI is shown with the docked KFKT tetrapeptide in ball-and-stick representation (docking score -6.3 kcal/mol). Surfaces are colored according to vacuum electrostatics (kT/e) calculated in PyMOL (blue: (+), red: (-)) for charged regions. The enlarged view illustrates that the two Lys residues interact with the negatively charged deep surface groove and a shallow pocket, respectively. Phe aligns with a hydrophobic surface patch, and Thr occupies a neutral/polar region, stabilizing KFKT’s orientation within COPI’s binding groove. Scale bar, 5 µm.

#### Engineering Novel Motifs for Enhanced ER Retrieval of Opsin-functional OPN1SW

Given the involvement of the C-terminal Lys residue in odorant GPCR trafficking (*66*) and the interaction of di-Lys motifs with COPI and the subsequent vesicular transport system (*67, 68*), we first examined interactions between the di-Lys retention motifs, KXKXX or KKXX, and COPI using available PDB structures (Supplementary Fig.6). We also examined the types and frequencies of crucial bonding interactions between di-Lys motifs in Golgi- and ER-resident proteins, such as KKTN in Wbp1, KTKLL in Emp47, KKLV in p25, and EKEKSD in DDOST with COP (Supplementary Table 9). The crucial interactions are discussed in the legend of Supplementary Fig.6. In all COPI structures analyzed, Asp98 and Tyr99 on the COPZ subunit emerged as critical interacting residues with di-Lys motifs (Supplementary Fig.6). Among the motifs evaluated, the KXKXX sequence, EKEKSD, showed the highest binding propensity to COPI, indicating its potential as a scaffold for retention-motif optimization.

To improve KXKXX – COPI binding affinity, we used Maestro BioLuminate, which uses a Monte Carlo search algorithm to perform Affinity Maturation Calculations (AMC) (*69–71*). Single-point mutations of EKEKSD at C3 Glu to Lys and C5 Ser to Lys exhibited higher affinities for COPI: -10.28 kcal/mol and -10.49 kcal/mol, respectively (Supplementary Fig.6b). The KXKX configuration likely gains this enhanced affinity due to additional interactions, including two supplementary hydrogen bonds, strengthened new π-cation interactions with Phe142 (within a 4 Å cutoff), and salt-bridge networks with Asp98 and Tyr99, as in other di-Lys-containing motifs (Supplementary Table 9, arrow). Introducing Phe at the second position in the KXKX motif fostered an additional π-cation interaction and expanded the hydrogen-bonding network (Fig. 3d). When engineering an optimized KXKX from EKEKSD, substitution of Ser with Lys also facilitated a novel salt bridge and a hydrogen bond with Glu248. Finally, the Asp substitution with Thr enabled a new hydrogen bond with Arg59. These strategic substitutions yielded a new ER targeting motif, KFKT, which also exhibited π-cation interactions with Arg101 of COPI, which may collectively enhance cargo protein retention relative to the parent EKEKSD motif. Analysis of the electrostatic surface potential map of the KFKT peptide docked to COPI showed that the positively charged Lys residues are positioned toward the deep, electronegative surface pockets of COPI, and the Phe is positioned in the shallow surface pocket of COPI (Fig. 3e).

We next generated OPN1SW-mCherry mutants carrying these potential COPI retrieval motifs at the C-terminus: KXKXX (e.g., KTKLL and KEKSD) and KKXX (e.g., KKLV and KKTN), and the optimized KFKT motif (Supplementary Fig.7). We confirmed subcellular localizations using the ER marker CFP-KDEL. Although these di-Lys motif-inserted opsins still exhibited the PM, PM-EM, and a minor primarily EM population, their EM population uniquely displayed a novel receptor expression pattern characterized by a dense perinuclear ER distribution. Among these new retrieval motifs tested, only KKLV and KKTN showed functional ER opsins. Interestingly, compared with the lower percentage of ER-positive cells observed for natural di-Lys motif-modified opsins, OPN1SW-mCherry-KFKT exhibited the highest ER cell population (10 ± 1%) and a unique ER-exclusive expression pattern that colocalized with the ER marker (Supplementary Fig.8a). Most importantly, the entire EM pool of OPN1SW-mCherry-KFKT was functional and recruited miniGsi upon blue light stimulation (Supplementary Fig.8a). This suggests that enforcing retrograde transport from the Golgi to the ER, or intra-Golgi transport, does not abolish receptor activity but instead confines it signaling to intracellular compartments. In the Golgi, premature GPCRs undergo crucial PTMs, such as glycosylation (*72*), palmitoylation (*73*), and sulfation (*74*), and are sorted into transport vesicles for delivery to their final cellular destinations, primarily the PM (*75–77*). In this case, because of the COPI-interacting peptide in OPN1SW-mCherry-KFKT, fully processed and functional opsin is successfully redistributed back to the ER after maturation. To improve the ER exclusivity of OPN1SW-mCherry-KFKT, we generated OPN1SW-mCh–KDEL-KFKT. Here, the percentage of cells with functional receptors on the ER increased by over 2-fold to 22 ± 1% (Supplementary Fig.8b).

We next combined CalRP to increase ER retrieval of the opsin, generating CalRP-OPN1SW-mCh–KDEL-KFKT (Fig. 3b). This variant showed a pronounced increase in the ER-exclusive population, reaching 52 ± 3%, was fully functional, and induced miniGsi recruitment to the ER as robustly as the PM-localized receptors recruit the same sensor to the PM (Fig. 3b-Plot). Hence, we refer to this optimized ER-targeted opsin as “endoBlue” hereafter. We confirmed endoBlue localization by coexpressing a PM marker (Lyn-mTq) and an ER marker (CFP-KDEL) with either OPN1SW WT or endoBlue. While the WT receptor is primarily expressed on the PM, endoBlue predominantly accumulates in the ER around the nucleus and colocalizes with the ER marker (Fig. 3c).

Because transmembrane proteins possess di-Lys motifs for ER retrieval (*28, 34, 58*), to confirm that EM localization of endoBlue is due to the opsin, not the attached fluorescent protein, we added the KFKT motif to the C-terminus of mCherry, a cytosolic protein (Supplementary Fig.8c). The resulting mCherry-KFKT was not localized to the EM, indicating that this process is specific to TM proteins with a di-Lys motif. Untagged endoBlue was also generated by removing the fluorescent tag (Supplementary Fig.8d) to confirm trafficking and activation of endoBlue. When monitored in HeLa cells also expressing mCherry-miniGsi, as in the tagged version, a subset of untagged endoBlue cells exhibited ER-exclusive sensor recruitment upon blue light and reversed upon termination, indicating a similar trafficking profile between tagged and untagged versions (Supplementary Fig.8d).

#### EndoBlue Trafficking Mechanism Characterization

Using pharmacological inhibitors of the COPI and COPII pathways (Fig.4a) as well as COPI knockdown, we characterized the proposed trafficking machinery of endoBlue. Brefeldin A (BFA) selectively inhibits COPI assembly and indirectly impairs COPII-mediated ER exit by rapidly disassembling the Golgi apparatus, thereby retarding receptor maturation (*78–81*). HeLa cells transiently expressing Venus-miniGsi and either endoBlue or OPN1SW were exposed to BFA concentrations ranging from 50 to 1000 nM (10 hours after transfection). BFA treatment resulted in dose-dependent accumulation of signaling-deficient OPN1SW at EMs (Fig. 4b, top panel, Plot: red line). This observation suggested that receptor maturation and subsequent trafficking to the PM likely require ER exit via COPII. HeLa cells expressing endoBlue also showed 100% EM localization upon exposure to sub-micromolar BFA. However, similar to ER-bound OPN1SW, this ER-endoBlue was also activation-deficient (Fig. 4b, bottom panel, Plot: black line). This suggests that, in addition to inhibiting ER exit via COPII, inhibiting COPI-mediated retrograde trafficking may have prevented endoBlue from becoming signaling-competent.

**Figure 4.**
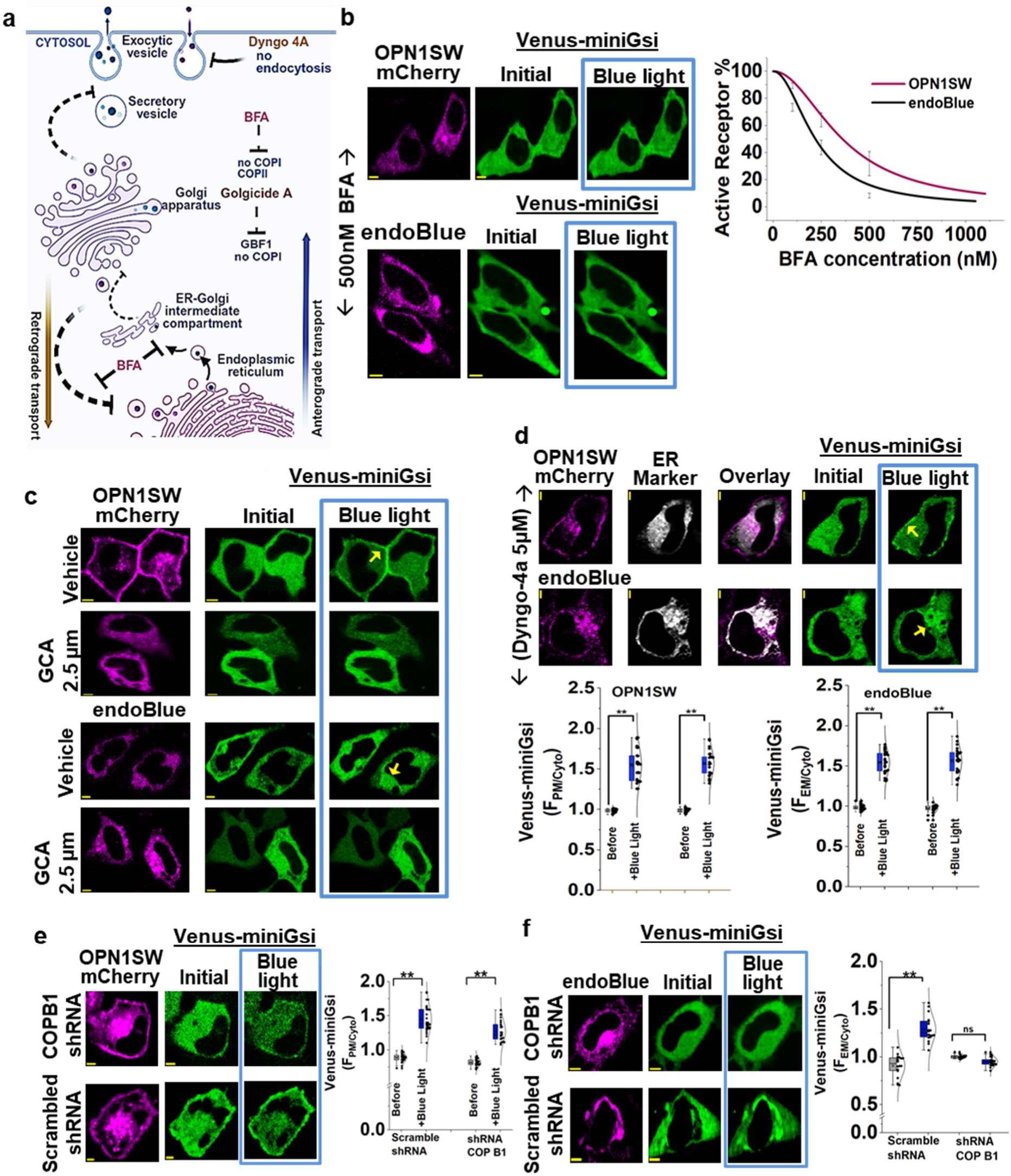
COPI-dependent receptor trafficking underlies ER localization of functional endoBlue. **a** Schematic of the secretory and endocytic pathways, showing where each pharmacological inhibitor acts. Brefeldin A (BFA) and Golgicide A (GCA) inhibit the ARF GEF GBF1, thereby blocking COPI vesicle formation and anterograde and retrograde ER–Golgi transport. Dyngo-4a inhibits dynamin, thereby blocking endocytosis. **b** Images of HeLa cells expressing OPN1SW-mCherry or endoBlue together with Venus-miniGsi, treated with 500 nM BFA for 10 h, with Venus-miniGsi before (Initial) and after blue-light stimulation (Blue light). The graph shows the percentage of receptor activity as a function of BFA concentration (0–1000 nM) for OPN1SW (magenta, N=80 cells) and endoBlue (black, N=90 cells); averaged data were fitted with the Hill-1 function. **c** OPN1SW-mCherry and endoBlue cells treated with vehicle or 2.5 µM GCA for 10 h, showing Venus-miniGsi before and after blue light. Yellow arrows mark Venus-miniGsi recruitment after blue light in vehicle-treated cells. **d** OPN1SW-mCherry (n=50) and endoBlue (n=50) cells co-expressing an ER marker, CFP-KDEL, treated with 5 µM Dyngo-4a for 10 h. Images show the receptor, the ER marker, the overlay, and Venus-miniGsi before and after blue light. (Supplementary Table 10-11). Yellow arrows indicate Venus-miniGsi recruitment. The graphs below quantify Venus-miniGsi (F_PM/Cyto) before and after blue light for OPN1SW (left) and endoBlue (right pair). **e** OPN1SW-mCherry cells also expressing COPB1 shRNA-I or scrambled shRNA, showing Venus-miniGsi before and after blue light. The graph shows Venus-miniGsi (F_PM/Cyto) before and after blue light for each condition (n=80) (Supplementary Table 11). **f** The same experiment as **e** in endoBlue cells. Blue light recruited Venus-miniGsi in scrambled-shRNA cells, but not in COPB1 knockdown cells (Supplementary Table 12) (n=57, dots represent individual cells per condition from 3 independent experiments). Statistics: one-way ANOVA; **p < 0.01; ns, not significant. Scale bars, 5 µm.

To determine whether COPI-dependent trafficking is required to generate the functional ER-resident pool of endoBlue, HeLa cells expressing either WT-OPN1SW or endoBlue were treated overnight with 2.5 µM Golgicide A (GCA), a potent, selective, and rapidly reversible inhibitor of the cis-Golgi Arf-GEF GBF1, which recruits the COPI coat complex from the cytosol to Golgi (*82*). GCA therefore arrests both soluble and membrane-bound cargo at the ER–Golgi intermediate compartment, while endocytosis remains unaffected (Fig. 4c) (*82*). In addition to endoBlue, GCA treatment also arrested WT-OPN1SW in the ER in a nonfunctional state, indicating that Golgi transit is required to generate a signaling-competent receptor (Fig. 4c). These data demonstrated that GBF1– Arf1–COPI axis facilitates bidirectional traffic of OPN1SW and endoBlue at the ER–Golgi interface (*83, 84*). We ruled out endocytosis of PM-bound receptors composing the ER-residing functional endoBlue pool by exposing cells overnight to Dyngo-4, which blocks dynamin-dependent endocytosis (*85, 86*). Dyngo-4a treatment did not alter functional endoBlue localization at the ER, as shown by mini Gsi sensor recruitment to the ER upon blue light exposure (Fig. 4d and the plots), indicating that the ER-localized active pool is not derived from retrograde traffic of endocytosed, functionally mature surface receptors on the PM. Because HeLa cells express both COPI and COPII subunits (Supplementary Fig.9a), we also used a genetic approach to knockdown COPB1 (which encodes the β-COP subunit of coatomer) and examined endoBlue ER trafficking. We used shRNAs targeting COPB1 to test knockdown: shRNA-I (TRCN0000380811) and shRNA-II (TRCN0000323375), along with a scrambled shRNA control. OPN1SW control traffics to the PM and is activatable regardless of shRNA expression (Fig. 4e). In contrast, COPB1 knockdown with shRNAI eliminated the activatable endoBlue population from the ER, whereas endoBlue activity remained intact in the scrambled-shRNA control (Fig. 4f). We confirmed effective COPB1 knockdown using RT-qPCR, with GAPDH as the housekeeping gene (Supplementary Fig.9b). The inactive endoBlue observed under COPB1 knockdown conditions suggests that COPI retrieves endoBlue to the ER.

Further, these observations are consistent with the nonfunctional ER-bound OPN1SW mutants we constructed by mutating the terminal di-acidic motifs of OPN1SW, both the Nt and Ct, which are impaired in anterograde trafficking (Fig.2). Overall, our data establish that COPI-mediated retrograde retrieval of endoBlue generates the ER-localized functional receptor pool. Cycloheximide exposure, which blocks translation elongation, rendered both WT-OPN1SW and endoBlue nonfunctional (Supplementary Supplementary Fig.9c), indicating that the activatable receptor pool is continuously replenished by de novo synthesis and processing. These results cumulatively indicate that ER localization alone is not sufficient for receptor function: endoBlue anterograde trafficking from the ER to the Golgi, followed by Golgi-dependent maturation, is required before a functional receptor can undergo retrograde trafficking to the ER. Consistent with data from the BFA, GCA, COPB1-shRNA, Dyngo-4a, and cycloheximide, an endoBlue trafficking model can be established where receptors that cannot exit the ER (including di-acidic mutants or newly synthesized protein) are strongly trapped in the ER without completing this trafficking/maturation process and show no or a markedly reduced activatable receptor population, and endoBlue acquires function only after COPI-dependent transit and retrieval to the ER, independently of endocytosis of the PM-bound functional receptors.

### Reversible optical control of endoBlue at the ER

#### ER-exclusive temporal control of endoBlue activity in single cells

We first examined whether endoBlue is expressed exclusively at the ER and whether it shows no opsin activity at the PM in ER-only HeLa cells expressing endoBlue, Venus-miniGsi, and the PM marker Lyn-mTq preincubated with 11-*cis*-retinal. First, cells were imaged using time-lapse confocal microscopy at 30 Hz for mCherry (594/630 nm) and Venus (515/540 nm) for 30 s to capture the pre-activation baseline (Fig. 5a). Cells were then exposed to blue light (445 nm) to activate endoBlue while imaging mCherry and Venus. Upon blue-light illumination, the Venus-miniGsi sensor was recruited exclusively to the ER endoBlue locations with no detectable recruitment to the PM (Fig. 5a, yellow arrows). To accurately quantify compartment-specific sensor recruitment without bias, we used the Imaris machine-learning segmentation tool to segment cells with Lyn-mTq as the PM marker and mCherry as the ER marker (endoBlue), and to track Venus distribution dynamics on each surface. The reversibility of the endoBlue activity was examined by switching the blue light ON and OFF at user-defined time points during time-lapse imaging (Fig. 5a Plot). The sensor recruitment halftime was unprecedentedly fast at 3.6 ± 0.9 s.

**Figure 5.**
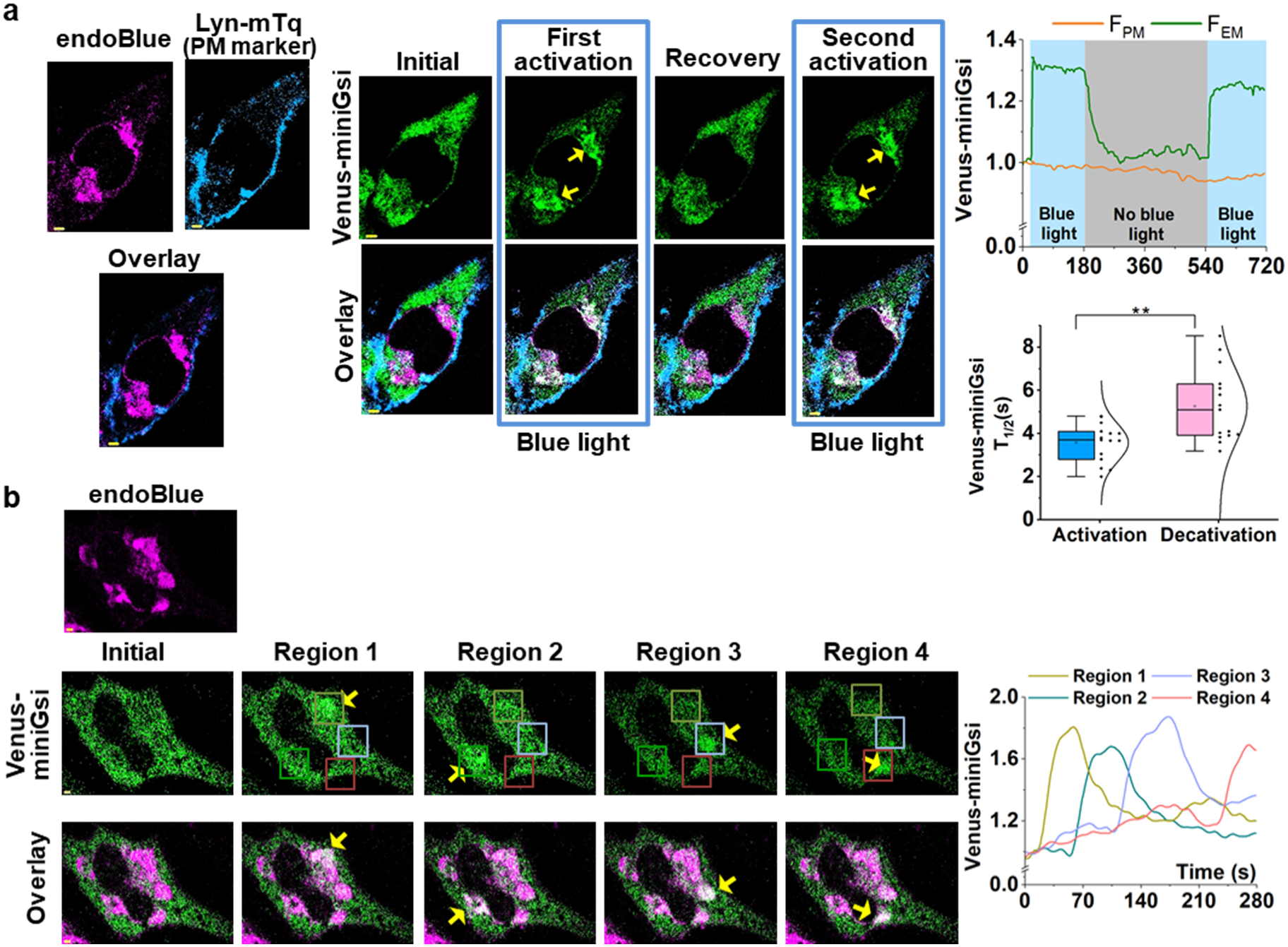
Optical control of reversible, ER-exclusive activation of endoBlue with sub-organelle precision. **a** Reversible activation of endoBlue at the ER in HeLa cells expressing endoBlue, the PM marker Lyn-mTq, and Venus–miniGsi. Upon blue-light stimulation, the cytosolic Venus–miniGsi sensor rapidly recruits to ER-bound endoBlue (indicated by yellow arrows). Sensor dissociates from endoBlue upon blue light termination and re-recruits upon a second blue-light pulse. The overlay images (i.e., miniGsi, endoBlue, and PM marker) further show the exclusive endoBlue activation at the ER. The plots show the dynamics and quantification of Venus–miniGsi at ER (FEM) compared with the PM (FPM). Fluorescence traces are normalized to baseline, confirming that signaling originates exclusively from EM, while the PM remains absent with the sensor. The whisker box plot shows the half-times (T_1/2_ s) of blue light-dependent endoBlue activation (3.6 ± 0.9 s) and deactivation (5.2 ± 1.7 s) (n=15 cells) (mean ± standard deviation from ≥3 independent experiments, one-way ANOVA with Tukey comparisons, **P < 0.05) (Supplementary Table 14). **b** Sub-ER endoBlue activation: spatially confined ∼1-µm² blue light photoactivation (PA) at defined sub-ER regions (ROI) induced Venus–miniGsi recruitment exclusively to the illuminated region; yellow arrows: user-defined ROI for endoBlue activation. Merged images highlight receptor–sensor colocalization within discrete ER sub-regions. Line plot: Venus–miniGsi dynamics at each ROI. Fluorescence traces show ROI-specific temporal segregation between sensor recruitment and recovery profiles. Scale bar, 5 µm.

Additionally, upon blue light termination at 180 s, the sensor reversed to the cytosol with a halftime of 5.2 ± 1.7 s (Fig. 5a, whisker box Plot). Subsequent blue light re-illumination restored receptor activation, confirming that activation is fully reversible within seconds (Fig. 5a, Plot). Notably, cells that displayed exclusive ER endoBlue localization showed no detectable PM GPCR activity, demonstrating the feasibility of using endoBlue to optically control GPCR activity restricted to the ER. In contrast to α2-AR, which showed significantly delayed EM receptor activation (∼350 s T_1/2_, Fig. 1d) and could not be switched OFF at the user’s will, endoBlue delivers unprecedented spatiotemporal precision. Additionally, exclusive activation of G_i_-coupled GPCRs at the ER was not possible without engaging their PM counterparts (Fig. 1a), underscoring another significant advantage of our approach.

#### Reversibility and repeatability of endoBlue activation with sub-organelle resolution

To assess the feasibility of optically controlling endoBlue in user-defined sub-ER regions of a cell, we used a fluorescence recovery after photobleaching/photoactivation (FRAP–PA) device coupled to a 445 nm laser, with power attenuated to 0.5 µW/µm², to perform only photoactivation (PA) without photobleaching. Blue light illumination of a localized, 1 µm^2^ area of endoBlue on individual ER sacs triggered rapid sensor recruitment exclusively to the illuminated area, while non-illuminated regions remained unchanged, despite the presence of endoBlue (Fig. 5b). When the blue light was terminated, the recruited sensor dissipated. Similarly, we were able to switch the blue light-PA location and control opsin activation in newly exposed ER regions (Fig. 5b, blue arrows). The activation dynamics of endoBlue in different sub-organelle regions are represented in the plot. (Fig. 5b, Plot). The kinetics of sensor recruitment and opsin activity depend solely on the space-time variability of the blue-light stimulus, which can be controlled in a user-defined manner. To avoid unintended opsin activation from sensor imaging light exposure, we titrated down the 515- and 594-nm laser intensities to the minimum required levels. As a result, mini-Gi recruitment fully recovered after termination of 445-nm stimulation while 515- and 594-nm imaging continued, indicating no detectable residual opsin activation from these wavelengths. To minimize spectral overlap, we used laser excitation sources with a narrow 2-nm bandwidth. To our knowledge, we show here for the first time that a GPCR can be activated with sub-ER resolution in the same organelle at different locations, as light can be delivered to an exact point in the cell with diffraction-limited precision.

#### A brief exploration of activated endoBlue signaling at the ER

Evidence for G-protein activation at endomembranes has been shown to vary substantially among intracellular compartments, and most has emerged from studies of endosomal Gs signaling. Recent evidence shows that endosomal GPCRs activate Gi/o independently of internalized GPCRs (*87*). In contrast, direct evidence for local activation of endogenous Gi heterotrimers by GPCRs residing at the endoplasmic reticulum or Golgi apparatus remains limited, and can partly be justified by the substantially lower abundance of endogenous heterotrimers on the ER, Golgi, and mitochondria (*88*). Therefore, here we measured whether endoBlue activation in the ER modulates signaling downstream of heterotrimers differently from WT-OPN1SW at the PM using several assays. To measure ER Ca²⁺, we used a genetically encoded ER-targeted Ca²⁺ sensor (ER-GCaMP6) (*89*). Compared with cytosolic calcium (∼0.1 μM), ER calcium concentration is maintained at a significantly higher level (100-800 μM), which plays crucial roles in cellular physiology, including protein folding, inter-organelle communication, metabolism, and stress management (*90–93*). Upon WT-OPN1SW activation at the PM, ER calcium levels gradually decreased (Fig. 6a, line plot) due to Ca²⁺ mobilization to the cytosol. This gradual decrease in ER Ca²⁺ upon WT OPN1SW activation fits the canonical free Gβγ-PLC-induced PIP2 hydrolysis and subsequent signaling, the G_i_-mediated cAMP reduction, or both (*94, 95*). It could also reflect modest reductions in ER refilling. Pertussis Toxin (PTX) treatment (250 ng/mL overnight) eliminated this OPN1SW-induced ER calcium reduction, indicating that the observed Ca²⁺ response is dependent on Gi/o G-protein heterotrimer activation. Interestingly, endoBlue activation triggered an ER Ca²⁺ surge that was also PTX-sensitive (Fig. 6b, line plot). We performed control experiments without retinal addition or blue-light exposure. Those cells did not exhibit any detectable change in fluorescence of the ER-GCaMP6 sensor (Fig. 6c, whisker box plot; Supplementary Fig.10a, b). The data from the reagent-blind experimenter also recapitulated these results (Supplementary Fig.10c). These data collectively suggest that, although both OPN1SW and endoBlue-induced ER Calcium responses are G protein-dependent, the opposing nature arises from opsins’ differential localization, i.e., PM vs. EMs (Fig. 6a and b, line plots).

**Figure 6.**
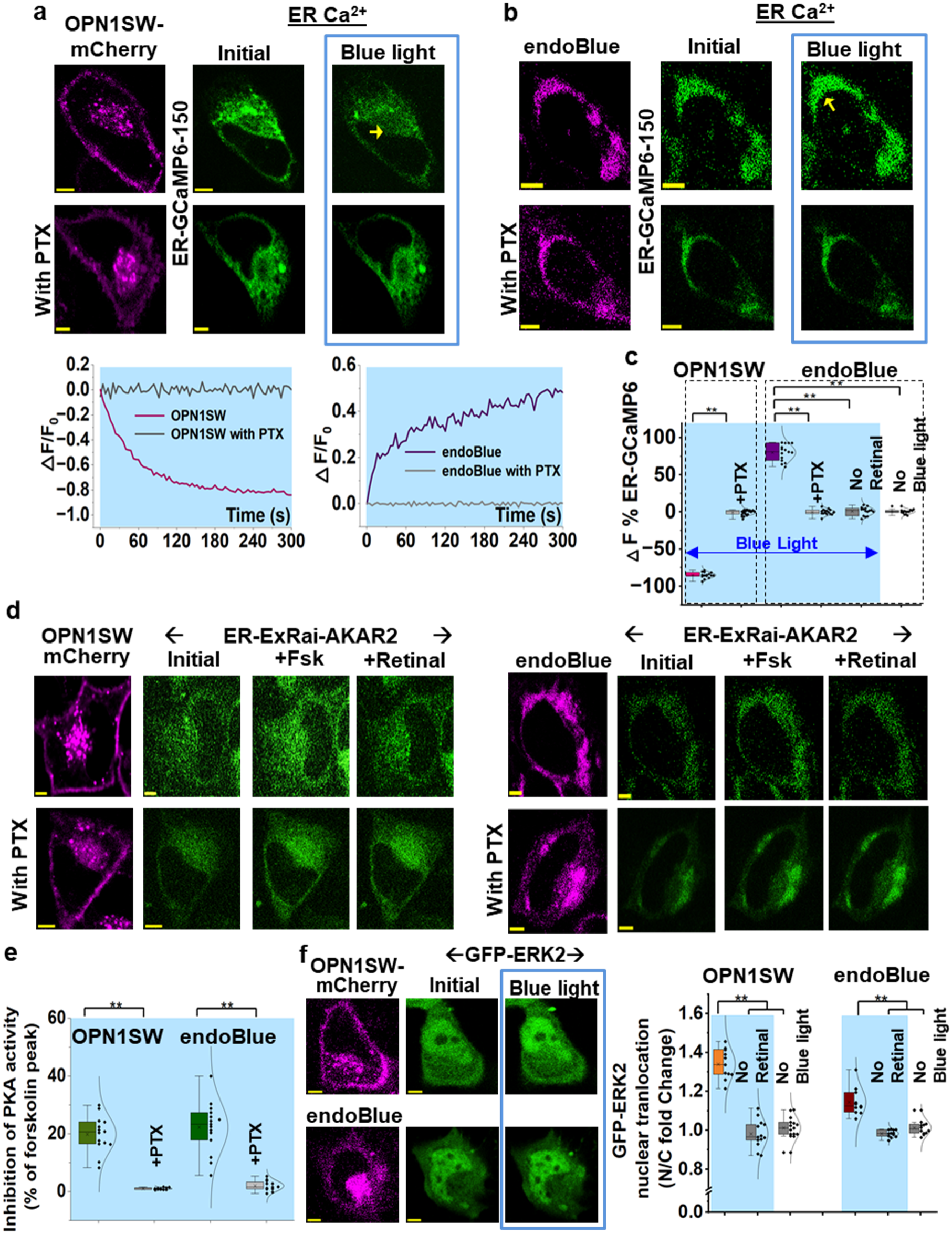
A brief survey of blue-light-triggered endoBlue signaling at the ER. **a** HeLa cells co-expressing an ER-targeted Ca²⁺ sensor, ER-GCaMP6-150, and OPN1SW, exposed to 11-cis retinal and treated with or without PTX. The initial and blue-light-exposed states of the sensor distributions are shown. Cells without PTX treatment show robust sensor fluorescence loss, indicating ER Ca²⁺ loss, whereas sensor fluorescence in PTX-treated cells remained unchanged. The plot represents the kinetics of the ER Ca²+ sensor without PTX and with PTX incubation **b**. In endoBlue-expressing cells, without PTX treatment, ER-GCaMP6-150 showed increased fluorescence, indicating an ER Ca²⁺ increase, while it remained unchanged in cells exposed to PTX. The plot shows the kinetics of the ER Ca²+ sensor**. c** The whisker box plot showing % ΔF (% change in ER Ca²⁺ sensor fluorescence) for OPN1SW (n=15), OPN1SW with PTX (n=24), endoBlue (n=15), endoBlue with PTX (n=16), blue light control (n=15), and retinal control (n=15), analyzed by one-way ANOVA with Tukey comparisons (**P < 0.05) from ≥3 independent experiments (Supplementary Table 15). **d** Cells co-expressing OPN1SW (n=25) (Supplementary Table 16) or endoBlue (n=27) (Supplementary Table 17) and the ER-targeted PKA biosensor ER-ExRai-AKAR (green), without or with pertussis toxin, shown at baseline, after forskolin (20 µM) and IBMX (100 µM), and after addition of 11-cis retinal with blue light. **e** ER-localized endBlue-induced PKA activity inhibition, measured as a reduction of forskolin-induced ER-ExRai-AKAR2 signal. At the sensor activity peak, 11-cis retinal was added to activate endoBlue. Addition. Each point is one cell from 3 independent experiments. **p < 0.05, one-way ANOVA. **f** Measurement of ER endoBlue-activation-induced ERK2-GFP nuclear translocation: Cells co-expressing OPN1SW (N=35) (Supplementary Table 18) or endoBlue (N=39) (Supplementary Table 19) and GFP-ERK2 (green), before and after blue light. ERK2-GFP nuclear translocation, calculated per cell as the nuclear-to-cytosolic ratio after blue light divided by the ratio before, in cells with or without blue light, or without retinal. **p < 0.05. Scale bar, 5 μm.

Three main processes tightly regulate ER Calcium homeostasis: (a) Uptake of Ca²⁺ into the ER lumen by Ca²⁺ pumps - sarco/endoplasmic reticulum Ca²⁺-ATPase (SERCA) (*96*) and secretory pathway Ca²⁺-ATPase (SPCA1) (*97*) ; (b) Luminal Ca²⁺-binding proteins (*98*); and (c) Ca²⁺ is released to the cytosol via inositol 1,4,5-trisphosphate receptors (IP₃Rs) (*99*) and ryanodine receptors (RyR1, RyR2) (*100, 101*). Although the exact mechanisms require investigation and are beyond the scope of this study, our data may support a model in which SPCA1-dependent mechanisms, luminal buffering, and/or local IP₃R/RyR closure regulate ER Ca^2+^ dynamics.

Although cAMP regulation by cell-interior Gs-coupled GPCRs has been shown previously (*102–105*), how Gi-coupled GPCRs at endomembranes influence this pathway remains underexplored(*106*). Here, using an ER-targeted ExRai-AKAR2, a single-fluorophore reporter with a large dynamic range that detects localized small activity changes in cAMP on the ER surface through enzymatic signaling amplification by Protein Kinase A (PKA)(*107*), we first examined how endoBlue activation influences forskolin-induced cAMP by using cytosolic cAMPr that detects direct stoichiometric cAMP inhibition, and a clear persistent inhibition on the ER surface was not observed. Therefore, we used ER-targeted ExRai-AKAR to trace cAMP inhibition in real time. Our results showed blue-light-induced activation of endoBlue suppressed forskolin/IBMX-stimulated ER PKA activity. Blue-light-induced activation of both OPN1SW at the PM and endoBlue at the ER suppressed forskolin/IBMX-stimulated ER PKA activity (Fig. 6d, e). PTX abolished this suppression, indicating that the effect depends on Gi/o signaling. In contrast to the Gs-GPCR-induced cAMP increase in the Golgi reported previously, our data here demonstrate that an inhibitory signal generated at an endomembrane also could reduce ER PKA activity, also suggesting that endoBlue enables Gi/o activation to be restricted to a defined subcellular region.

Gβγ has been shown to induce Extracellular Signal-Regulated Kinase (ERK) activation via a ras-dependent pathway (*108*), and since Gi-GPCRs are strong triggers of Gβγ signaling, Gi-coupled GPCRs have been shown not only to activate ERKs but also to induce their translocation to the nucleus(*109*). Also, recent studies have shown Gi/o G protein activation by endomembrane opioid receptors, inducing phosphorylation of downstream effectors, though elevated ERK phosphorylation was not demonstrated through exclusive activation of GPCRs on the ER. Therefore, we probed the effect of blue-light-induced activation of both OPN1SW at the PM (Fig. 6f, top panel) and endoBlue at the ER (Fig. 6f, bottom panel) on the cytosolic GFP-ERK2 ratio (Fig. 6f plot). Consistent with the reported pathway, OPN1SW activation promoted ERK2 nuclear translocation compared with blue light alone and retinal alone controls. Interestingly, although to a lesser extent, endoBlue activation at the ER also resulted in robust ERK2 nuclear translocation, suggesting that an EM pool of Gi/o coupled GPCRs can sufficiently induce this signaling pathway.

## Discussion

Some GPCRs at EM compartments, such as the ER and Golgi, can be activated by cell-penetrating ligands, whereas others show no activity. Clarifying how EM-localized GPCR activity compares to that of PM-bound GPCRs can enhance our understanding of their physiological roles and therapeutic potential. Little is known about what determines a GPCR’s EM localization, or whether it is functional upon ligand binding. Upon heterologous expression, we found that some orphan GPCRs localize exclusively to EM compartments. However, deorphanizing and characterizing them has been challenging due to limited information about their functional status. It is also interesting that some GPCRs, such as β2-AR and the δ-opioid receptor, are found both on the PM and at the ER and Golgi upon expression in specific cell types (*110, 111*).

Understanding the molecular processes required for an EM GPCR to become functionally activatable is therefore crucial. Elucidating the factors that contribute to EM GPCR maturation and activity could not only inform the physiological significance of GPCR subcellular localization but also help genetically and pharmacologically target their trafficking and function. Here, we recruited the molecular processes underlying COP pathway-governed protein trafficking and, to our knowledge, demonstrated for the first time the feasibility of targeting a functionally competent GPCR to EMs. The resultant optogenetic GPCR, endoBlue, reaches its active state in response to blue-light optical stimulation with unprecedented spatial and temporal precision. Our data indicate that ER-bound GPCR activation may elicit distinct signaling profiles compared to their PM counterparts. We additionally show a previously less-explored COPI-mediated, retrograde trafficking mechanism, which is likely to be involved in the broader GPCR trafficking landscape. Our findings also suggest that GPCR maturation requires ER exit followed by proper Golgi processing, and that failure to do so can result in signaling-incompetent GPCRs.

Given the dynamic nature of GPCR maturation and processing, and the insights we gathered here, we hypothesize that it is highly unlikely that a functional receptor could be trapped on a specific membrane exclusively for a prolonged period, unless the genetic makeup of the cell type interferes. However, because light can be focused on organelles with sub-micron resolution (∼200 nm radius), ER-targeted opsins can be controlled exclusively at sub-endomembrane regions, even in cells with both ER and PM opsin distribution, providing the community with unprecedented spatial and temporal control. Therefore, to our knowledge, no molecular tools like endoBlue are available for high-precision signaling control.

This work also highlights the pharmacological significance of membrane-permeable GPCR drugs, which can not only trigger distinct signaling from the EM receptor pool but also drive prolonged, unanticipated, and uncontrolled GPCR signaling. The observed slower mini-Gsi recruitment to the EM upon α2-AR activation reflects the kinetics of NE entry into cells, which, to our knowledge, has not been characterized before. The ability of α2-AR to produce both rapid PM signaling and delayed intracellular signaling likely provides a mechanism for the evolution of signaling over time. Our data set the paradigm for cell-penetrating GPCR ligands to continuously signal from EM-resident GPCRs after the disappearance of the extracellular ligand. Given the 10-30-fold higher surface area of the EM than that of the PM, this prolonged signal may significantly affect overall cell physiology. In addition, we show slower endomembrane activation kinetics for α2A-AR, and its duration will provide insight into the pharmacokinetics of cell-penetrating ligand-mediated GPCRs and the duration of endomembrane GPCR signaling. In other works, this evidence indicates that sustained β1-AR signaling from the EM mediates long-term effects, including transcriptional changes and stress responses such as cardiac hypertrophy, compared with the rapid, short-term contractile adjustments triggered by PM signaling (*103, 112*). Similarly, delayed and prolonged intracellular signaling from mGluR5, localized to the perinuclear region of neurons, has been linked to neuropathic pain and long-term depression (*113, 114*). Consequently, tools that selectively modulate EM GPCR activity and downstream signaling could enable new therapeutic strategies for diseases such as cardiac hypertrophy, metabolic syndrome, and addiction.

In contrast, our optogenetic approach, endoBlue, provides direct spatial and temporal control of GPCR activity at the ER, allowing signaling to be initiated and terminated independently of ligand diffusion and at the user’s discretion. ER-localized endoBlue provides the advantage of resolving the discrete signaling outcome of ER-resident GPCRs for overall cellular homeostasis without contamination from PM-resident GPCRs. Also, because cell-permeable ligands are not available for most GPCRs, subtle G protein activity at the ER and Golgi has been difficult to observe, as these compartments have limited heterotrimer availability. Given the proven onset of receptor activity and its termination upon blue-light command, we expect the endoBlue presented here to help probe incompletely understood GPCR-G protein signaling, particularly at the ER and Golgi.

## Materials and methods

### Reagents

The reagents used were as follows: Norepinephrine (NE) (Cayman Chemicals), Yohimbine (Cayman Chemicals), Brefeldin A (BFA, P212121), Golgicide A (GCA, Cayman Chemicals) Dyngo-4a (Cayman Chemicals), Cycloheximide (Cayman Chemicals), 11-cis-retinal (National Eye Institute, USA), Pertussis Toxin (PTX, Hello Bio), Polyethylenimine Linear (PEI-MW 40000, Abmole), forskolin (Cayman Chemical), IBMX (Cayman Chemical), and DMSO (Focus Biomolecules). Stock solutions of compounds were prepared according to the manufacturer’s recommendations. Before adding to cells, all stock solutions were diluted in 1% Hank’s balanced salt solution (HBSS, Gibco) or regular cell culture medium.

### DNA constructs

The DNA constructs used were as follows: α2-AR-CFP, OPN1SW-mCherry, OPN1SW-mTurquoise, ER Marker (CFP-KDEL), and Golgi marker (GalT-DsRed), which have been described previously (*115–117*). The Venus-miniGsi and mCherry-miniGsi were kindly provided by Professor N. Lambert’s laboratory, Augusta University, Augusta, GA. The Lyn-mTurquoise was constructed in the lab. The following mutants of di-acidic motifs ( ^3^EEE^6^ in the signal peptide, substitution with ^3^AAA^6^ and ^322^DESD^325^ motif substitution to ^322^AASA^325^) and EM retention motifs (KDEL, KTKLL, EAKKLV, KKTN, KEKSD, KDEL-KFKT) were introduced into OPN1SW by PCR amplification of the parent construct OPN1SW-mCherry in pcDNA 3.1 with overhangs containing expected amino acid motif sequences using NEB Q5 protocol, followed by Gibson assembly cloning (NEB). The addition of 17 amino acids to the CalRP signaling sequence was designed using NEBbase Changer, cloned using NEB Q5 Site-Directed Mutagenesis kits, and then assembled using the KLD master mix. The generation of (ΔE1, ΔE2, Δ9, Δ13) N-terminal truncated versions of OPN1SW, as well as an untagged version of OPN1SW and endoBlue, was achieved through linearizing the OPN1SW-mCherry vector and reassembling according to the NEB Q5 protocol. All cloned cDNA constructs were confirmed by sequencing (Genewiz). The endosome marker mTurquoise-Rab5a-7, the genetically encoded ER Ca^2+^ sensor ER-GCaMP6-150, ER-targeted ExRai-AKAR2 sensor (Addgene plasmid # 161756-erExRai-AKAR2) and GFP-ERK2 (Addgene plasmid #37145) were purchased from Addgene (plasmids #55578, #86918). The shRNA constructs targeting COPI target sequences 5′-TGCTGTTACCGGCCATATAAG-3 ′ and 5′-ATGATGATGTGGATCGAATTT-3′) were selected via the Broad Institute Genetic Perturbation Platform (GPP) Web Portal (TRCN0000380811-shRNA-I and TRCN0000323375-shRNA-II, respectively) and purchased from MilliporeSigma. The highest knockdown was observed for shRNA-I. The scrambled shRNA is a kind donation from Vani Kalyanaraman at Washington University in St. Louis.

### Cell culture and transfections

HeLa cells were originally purchased from the American Type Culture Collection (ATCC), USA. Recommended cell culture media: Minimum essential media (MEM-Corning, Manassas, VA), 10% Heat-inactivated dialyzed fetal bovine serum (DFBS-Bio-Techne), and 1% penicillin-streptomycin (PS-10,000 U/ml stock) were used to subculture cells at 70-80% using Versene-EDTA (Gibco) on 60 mm or 100 mm cell culture dishes (Cell Treat) in a humidified incubator at 37 °C, 5% CO_2_. For live-cell imaging experiments, cells were seeded on 14 mm glass-bottomed dishes at a density of 0.8-1×10^5^ cells. DNA transfections were performed using the Lipofectamine® 2000 (Invitrogen) reagent according to the manufacturer’s instructions. Briefly, the DNA amounts used for the transfection: α2AR-CFP, OPN1SW-mCherry, OPN1SW-GFP, OPN1SW-mTurquoise, and all engineered versions of OPN1SW: 0.8 μg; Venus-miniGsi: 0.4 μg; mCherry-miniGsi: 0.4 μg; Lyn-mTurquoise: 0.5 μg; CFP-KDEL: 0.5 μg; mCherry KFKT: 0.5 μg; GalT-DsRed: 0.4 μg; mTurquoise-Rab5a-7: 0.4 μg; and ER-GCaMP6-150: 0.8 μg. The respective DNA amounts were mixed with Lipofectamine 2000 and incubated for 20 min before adding them to cells according to the recommended protocol. Then, after 5 h, the transfection mixture was replaced with HeLa cell culture medium (5% DFBS, MEM, and 1% PS), and imaging experiments were performed 16-20 h post-transfection.

### Stimulation of cellular dynamic ligand micro-environment using ligand perfusion

Transfected HeLa cells with α2-AR-CFP and Venus-miniGsi sensor in a 14 mm glass-bottom dish were subjected to time-lapse imaging with a spinning disk confocal microscope (Yokogawa CSU-X1, 5000 rpm) with a 60X system, a 1.4 NA oil objective, and an iXon ULTRA 897BV back-illuminated deep-cooled EMCCD camera. Before stimulation, the dish containing transfected HeLa cells was filled with 3mL of 1X HBSS, pH 7.4. The peristaltic pump inlet valve was dipped into the solution in the glass-bottom dish, and image collection began. Next, the cells were activated by adding 10 μM NE. After 1-, 3-, 6-, 15-, and 30-minute ligand incubations, cells were washed with 1X HBSS (pH 7.4) by turning on the peristaltic pump (flow rate: 15mL/min). We used a total of 50 mL of 1X HBSS and maintained constant volume and time for all other experiments; images were captured and reported afterward. Wash X in the figure represents the state after incubation for that period. 1X HBSS (pH 7.4) was added externally to fill the empty cell chamber while time-lapse imaging continued. Finally, the second NE introduction, or 50 μM Yohimbine, was performed as per the experimental protocol.

### Identification of novel KFKT motif using computation

The crystal structures of TM proteins bearing C-terminal KKXX or KXKXX motifs were first analyzed (PDB IDs 4J73, 4J77, 4J78, and 4J86). Interactions between the retention motifs and the N-terminal WD-repeat domains of COPI and α-COP were identified. The retention motif, KEKSD, which has a high interaction profile with COPI, was selected for further optimization studies targeting OPN1SW (a 7-TM helical protein) to EMs. To find a retention motif with tight binding for the complementary surface patches at the center of the COPI propeller, an Affinity Maturation Calculation based on a Monte Carlo search algorithm was performed for combinations of mutations using Maestro, Schrödinger BioLuminate software (Schrödinger Release 2025-4: Maestro, Schrödinger, LLC, New York, NY, 2025). The mutation combinations were assessed and categorized, significantly improving the binding and stability of a retention motif-protein interaction. The absolute requirement of a two-Lys residue at the C-terminal was preserved, and a series of peptides was docked with the COPI complex. The structure of COPI (PDB ID: 4J77) was imported into the Maestro protein preparation wizard. The protein preparation was performed by optimizing H-bonds at pH 7.4 and adding the missing side chains Lys 261, Glu 263, and Lys 284, resulting in an RMSD of 0.3 Å. Then, protein-peptide docking was performed. Docked peptide poses were evaluated based on the 2D bonding interaction profile and docking score (kcal/mol). Using PyMOL 3.1+, the electrostatic potential map of KFKT docked to COPI was analyzed with the vacuum electrostatics option to assess the charged complementary profile of KFKT (*118*).

### Live cell imaging, image analysis, and data processing

The protocols, imaging methods, and acquisition parameters for live cell imaging were adapted from previously published work (*51, 119, 120*). Briefly, live-cell large-field imaging, cell population analysis, single-cell activation experiments, and inactivation experiments were performed using a spinning-disk confocal imaging system (Andor Technology) with a 60X, 1.4 NA oil objective and an iXon ULTRA back-illuminated deep-cooled EMCCD camera. All OPN1SW activation experiments were conducted in cells incubated with 1-5 μM 11-cis-retinal for ≥ 3 minutes. Photoactivation of cells and spatio-temporal light activation of PM, EM, and sub-organelle regions of interest were performed using a laser combiner with a 445 nm, 145 mW solid-state laser equipped with Andor® FRAP-PA by Andor iQ 3.1 software (Andor Technologies, Belfast, United Kingdom) that scanned blue light illumination at 1 ms/μm^2^. Optical input area for whole cell FRAP-PA varies from 100-400 μm^2,^ whereas FRAP-PA along the line ranges from 10-20 μm, and FRAP-PA for subcellular EM microdomain activation is 1 μm^2^. Fluorescent proteins such as OPN1SW-mCherry, engineered versions of OPN1SW-mCherry, and the mCherry-miniGsi sensor were imaged using 594 nm excitation and 624 nm emission settings. The Venus-miniGsi sensor was imaged using 515 nm excitation and 542 nm emission. The α2AR-CFP and OPN1SW-mTurquoise receptors, CFP-KDEL ER marker, and Lyn-mTurquoise PM marker were imaged using 445 nm excitation and 478 nm emission. The ER calcium sensor GCaMP6 and OPN1SW-GFP receptor were imaged using 488 nm excitation and 515 nm emission, respectively. The time-lapse images captured with a spinning-disk confocal imaging system were analyzed using Andor iQ 3.2 and Fiji-ImageJ 2.9.0 software (*121*). Briefly, mean fluorescence intensities were extracted from ROIs assigned to the desired cell areas (PM, EMs, and cytosol), and the background was subtracted from the time-lapse image data. The intensity traces from multiple cells were compiled in Excel (Microsoft Office®) and normalized to the baseline by dividing each dataset by the average initial stable baseline value. Normalized data were further processed using OriginPro.

### Pharmacological treatments with BFA, GCA, Dyngo-4a and cycloheximide treatment and tracing active cell populations

HeLa cells were seeded in a glass-bottom dish and transfected with OPN1SW or endoBlue with Venu-miniGsi sensor. After 10 h of transfection, cells were treated with a BFA concentration gradient (50-1000 nM), 2.5 µM Golgicide A, 5 µM Dyngo-4a, or 5 µg/mL cycloheximide. After 10 h of incubation, cells were washed and replaced with 1 mL of regular HeLa medium. (All prepared as stocks in DMSO and diluted into complete medium). Control cultures received an equivalent volume of DMSO. Next, cellular media were reconstituted with 5 μM 11-*cis*-retinal and incubated for 3 minutes before exposure to blue light. The percentages of active OPN1SW and the endoBlue receptor were calculated from miniGsi sensor recruitment after blue light exposure.

### RNA interference, cell imaging and RT-qPCR

HeLa cells in 100 mm dishes were grown to 70-80% confluence in MEM,10% FBS and 1% penicillin-streptomycin at 37 °C in a humidified 5% CO_2_ and then transfected with either COPB1 shRNAs (TRCN0000380811 and TRCN0000323375) or scrambled shRNA using PEI (MW 40,000) at a PEI: DNA ratio of 1:1 (w/w), with 9 µg plasmid per dish. The medium was changed 24 h post-transfection, and knockdown was allowed to proceed for 48 h. For Imaging experiments, HeLa cells were seeded in glass-bottom dishes, and 2 µg of each shRNA was transfected; after 24 h post-transfection, cells were transfected with OPN1SW or endoBlue with Venus miniGsi to trace activity. Total RNA was isolated using the Monarch® Spin RNA Isolation (NEB-Catalog # T2110S) as per the manufacturer’s instructions, including on-column DNase I digestion. An identical mass of total RNA (1000ng) from each condition was reverse transcribed in 20µl reactions using the LunaScript® RT SuperMix Kit (NEB-Catalog # T2110S) at 25 °C for 2 min, 55 °C for 10 min and 95 °C for 1 min. Quantitative PCR was performed on a QuantStudio Real-Time PCR System (Applied Biosystems) using 20 µl reactions containing 10-fold diluted cDNA, 0.25 µM of each primer, and 10 µl Luna® Universal qPCR Master Mix (NEB, Catalog # M3003S). (COPB1 sense-AACTTCCTGGACTTCTGATGAC, COPB1 antisense-GTCTCCCATCTGGAGTTGTTT, GAPDH sense-GTTGCCATCAATGACCCCTTC, GAPDH antisense-GTTCTCAGCCTTGACGGTG). Cycling conditions were 95 °C for 60s, followed by 40 cycles of 95 °C for 10s and 60 °C for 60s, with a melt curve acquired at the end of each run. Relative COPB1 expression was determined by the comparative Cq method using human GAPDH as the reference gene. The ΔCq values were normalized to the mean ΔCq of the scrambled shRNA sample to give a ΔΔCq, from which fold change was calculated as 2^−ΔΔCq. Statistical analysis was performed by ANOVA (p < 0.05 considered significant).

### Measurement of ER calcium level, ER cAMP and nuclear recruitment of ERK

To measure the calcium dynamics in HeLa cells, the ER Ca^2+^ sensor ER-GCaMP6-150 (Addgene plasmid # 86918) was transfected with WT OPN1SW and endoBlue. Time-lapse imaging was performed at 2 s intervals with a 20 ms exposure, with excitation at 488 nm and emission at 515 nm. Control experiments were performed without retinal incubation and without blue light exposure. The change in fluorescence relative to basal fluorescence (ΔF/F_o_) was analyzed. After 5 h of transfection, cells expressing OPN1SW and endoBlue with an ER Ca^2+^ sensor were incubated overnight with PTX (250 ng/mL) and subsequently imaged to assess ER Ca^2+^ levels upon receptor activation.To measure endoBlue-mediated cAMP inhibition of PKA enzymatic activity, we used an ER-targeted ExRai-AKAR2 sensor (Addgene plasmid # 161756-erExRai-AKAR2). Cells expressing OPN1SW and endoBlue were treated with 20μM forskolin and 100 μM IBMX to activate adenylate cyclase to increase the cAMP level. After 10 min, 5 μM 11-*cis-*retinal was added to activate opsin, and cAMP-mediated PKA activity was monitored for another 20 min. The nuclear translocation of ERK2 was traced by GFP-ERK2 (Addgene plasmid #37145).

### Experimental rigor and statistical analysis

Experimental image analysis was performed using Andor iQ 3.2 and ImageJ 2.9.0, and fluorescence intensities from regions of interest were normalized to their initial (baseline) values. Results were analyzed from multiple cells and presented as mean ± SD. Fluorescence involving the PM, cytosol, and EM was extracted using machine-learning segmentation and a Brownian motion algorithm in Imaris 11.0, with the PM or EM marker set as the mask. Data plotting and statistical analysis were performed using OriginPro software (OriginLab®). The time-dependent T_½_ of EM activation by NE ligand entry into cells was calculated using the Nonlinear Curve Fitting tool (NLFit) in OriginPro. The percent inhibition of receptor function with BFA treatment for OPN1SW and endoBlue was calculated using the Nonlinear Curve Fitting (NLFit) tool in OriginPro, and the IC_50_ values for BFA were shown for each receptor. One-way ANOVA was performed in OriginPro to assess the statistical significance of differences among two or more populations of signaling responses. Tukey’s mean comparison test was performed at the p < 0.05 and p < 0.0001 significance levels for the one-way ANOVA. All imaging experiments were repeated multiple times over multiple days to assess the reproducibility of the system. All statistical results are provided in Supplementary tables. As indicated in the main text, key experiments were repeated by reagent-blinded experimenters.

## Abbreviations

GPCRs: (G protein–coupled receptors);
α2-AR: (α2-adrenergic receptor);
NE: (Norepinephrine);
COPI: (coat protein complex I);
COPII: (coat protein complex II);
TM: (transmembrane);
SWS1: (vertebrate short-wavelength sensitive opsin 1);
OPN1SW: (Human blue-sensitive cone opsin);
WT: (wild-type);
PM: (plasma membrane);
ER: (endoplasmic reticulum);
EM: (endomembranes);
β1AR: (β1-adrenergic receptor);
FRAP-PA: (fluorescence recovery after photobleaching/photoactivation);
HBSS: (Hank’s balanced salt solution);
PDB: (Protein Data Bank);
ROI: (region of interest);
BFA: (Brefeldin A);
(PTX): Pertussis toxin;
CFP: (cyan fluorescent protein);
GFP: (green fluorescent protein) and mTq (mTurquoise).

## Acknowledgments

We thank the National Eye Institute for providing 11-*cis*-retinal. We thank the Saint Louis University Institute for Drug and Biotherapeutic Innovation for providing computational resources and access to Schrödinger software, funded by the Saint Louis University Research Institute. We also thank Sashima Liyanage and Kalana Bandara for their help with discussions and comments.

## Funding

NIH-NIGMS: grant numbers 1R35GM156270

## Author Contributions

C.R. conducted computational analysis of di-Lys motifs, performed most experiments, and analyzed the data. S.U. performed experiments in OPN1SW and OPN1SW-KDEL, assisted with imaging experiments and data analysis, and W.T. helped with data analysis and conducted experiments. H.B. performed the OPN1SW population analysis for the N-terminal-truncated experiment and analyzed the data. B.J. and D.R. helped with cloning steps and manuscript review. A.K. and C.R. performed the FRAP-PA sub-ER endoBlue experiment. C.R. performed the statistical analysis. A.K., C.R., S.U., and W.T. conceptualized the project, and A.K., C.R., W.T., and S.U. wrote the manuscript.

## Data availability

The datasets used and/or analyzed during the current study are available from the corresponding author upon reasonable request.

## Conflict of Interests

The authors declare no conflicts of interest concerning the contents of this article.

## Notes

### Competing Interest Statement

The authors have declared no competing interest.

