## Supplementary Figures and tables for "Endoplasmic reticulum-targeted Gi-opsin enables subcellular optogenetic control and provides insights into GPCR trafficking and activity"

[1] Department of Chemistry, Saint Louis University, Saint Louis, MO, USA
[2] Institute for Drug and Biotherapeutic Innovation, Saint Louis University, Saint Louis, MO, USA
*Corresponding author: wkarunarathne@slu.edu

### Figure S1

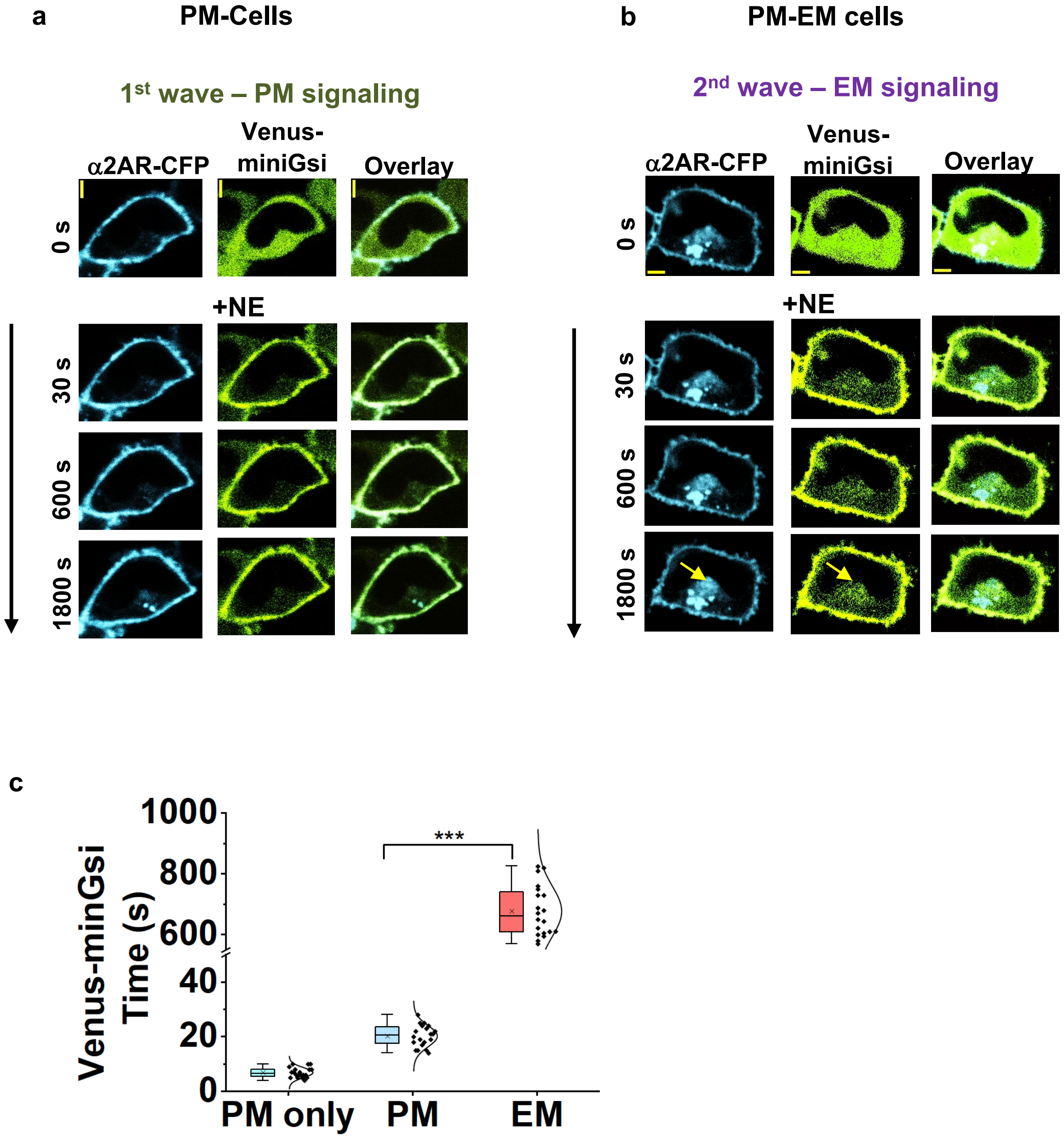

a
PM-Cells
1st wave – PM signaling
α2AR-CFP
Venus-miniGsi
Overlay
0 s
+NE
30 s
600 s
1800 s
b
PM-EM cells
2nd wave – EM signaling
α2AR-CFP
Venus-miniGsi
Overlay
0 s
+NE
30 s
600 s
1800 s
c
Venus-minGsi Time (s)
1000
800
600
40
20
0
***
PM only
PM
EM

**Supplementary Figure 1. The rapid-first and delayed-second waves of α2AR-mediated signaling from PM and endomembrane receptor pools. a** HeLa cells expressing α2AR–CFP (primarily at the PM) show a clear cytosolic distribution of Venus–miniGsi; upon NE (10 μM) addition, it translocates to the PM within seconds, indicating rapid activation of PM α2AR. Over the 1800 s imaging period, little to no sensor recruitment to the endomembranes was detected. **b** In addition to the PM pool, in a cell with noticeable EM α2AR expression, activation occurs in two waves. The first response is the rapid recruitment of Venus–miniGsi to the PM. As time progresses (30–1800 s), the sensor steadily accumulates at EMs (Yellow arrow), revealing a delayed but sustained second wave of α2AR activation arising from internal receptor pools **c**. Activation time highlights the temporal separation of these two signaling waves. The PM α2AR activates quickly (T ~ 6 s), whereas the EM receptors show markedly slower activation (T ~ 680 s), with PM sensor recruitment at ~20 s. Each point represents a single cell ($N = 60$; $n \geq 3$ independent experiments). Statistics were performed using one-way ANOVA with Tukey comparisons. ($***P < 0.001$) (Supplementary Table 8). Scale bar, 5 μm.

### Figure S2

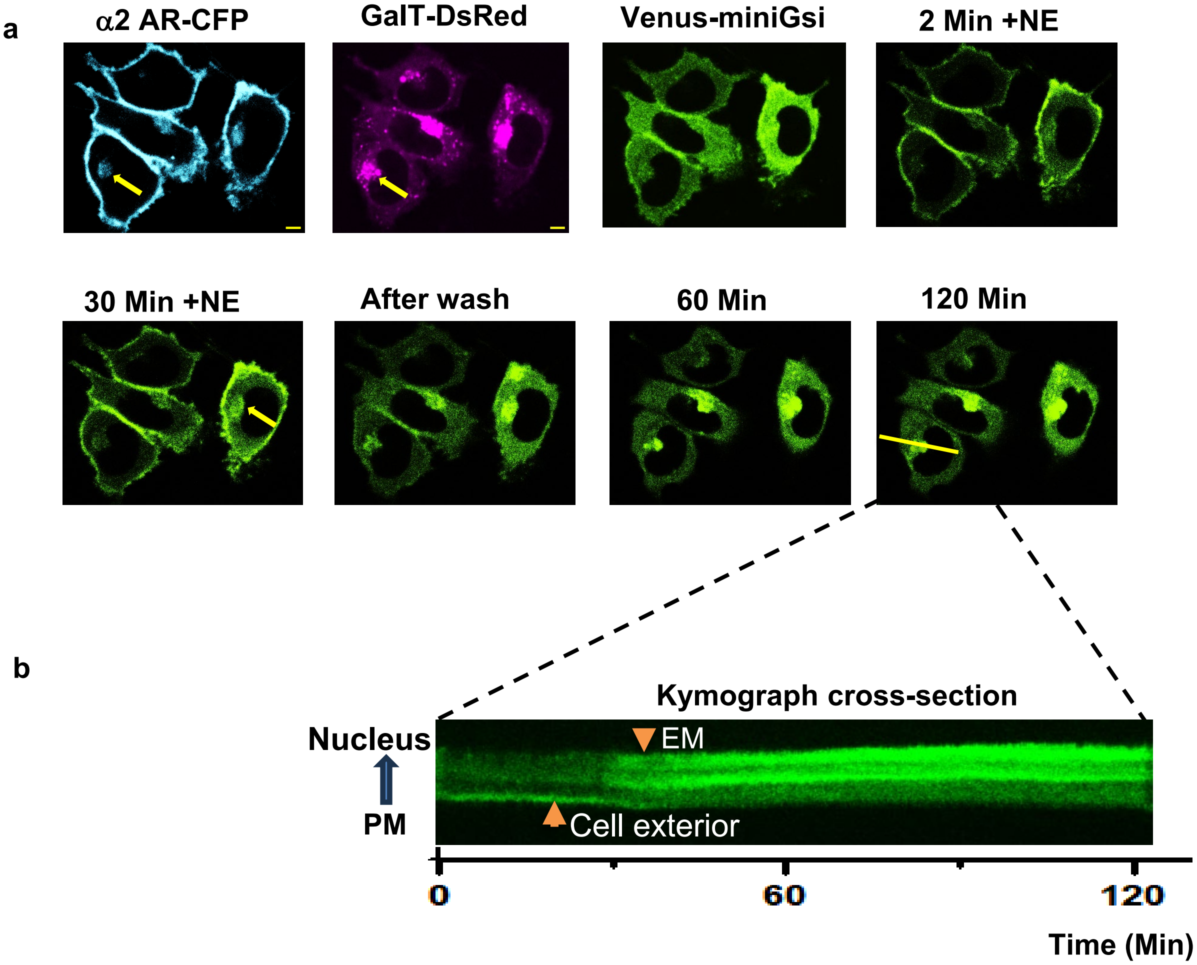


a
α2 AR-CFP
GalT-DsRed
Venus-miniGsi
2 Min +NE
30 Min +NE
After wash
60 Min
120 Min
b
Kymograph cross-section
Nucleus
PM
EM
Cell exterior
0
60
120
Time (Min)

**Supplementary Figure 2. Time-resolved EM α2AR activation by the NE entry into cells.**
**a** HeLa cells co-expressing α2AR-CFP, GalT-DsRed (Golgi marker), and the Venus–miniGsi sensor, exposed to NE (10 μM, after 2 min), were imaged for two hours for Venus. Rapid recruitment of the miniGsi sensor to the PM was observed immediately following ligand addition, while no immediate sensor accumulation at the EM was observed. A strong sensor accumulation EM compartments was observed only after 30 min, indicated by yellow arrows. Next, the external ligand in the cellular media was removed using a peristaltic pump in continuous mode. Despite ligand washout, miniGsi persisted at the EM, with clear dissociation of the sensor from the PM-residing α2AR. At 60 min and 120 min, robust sensor accumulation remained evident at EMs, indicating prolonged receptor activation driven by a stable intracellular reservoir of cell membrane-penetrated NE independent of extracellular ligand concentration. (N = 40 ≥3 independent experiments). **b** Kymograph generated from a cross-section of the cell illustrates miniGsi recruitment at both the PM and EMs over time. Scale bar, 5 μm.

### Figure S3

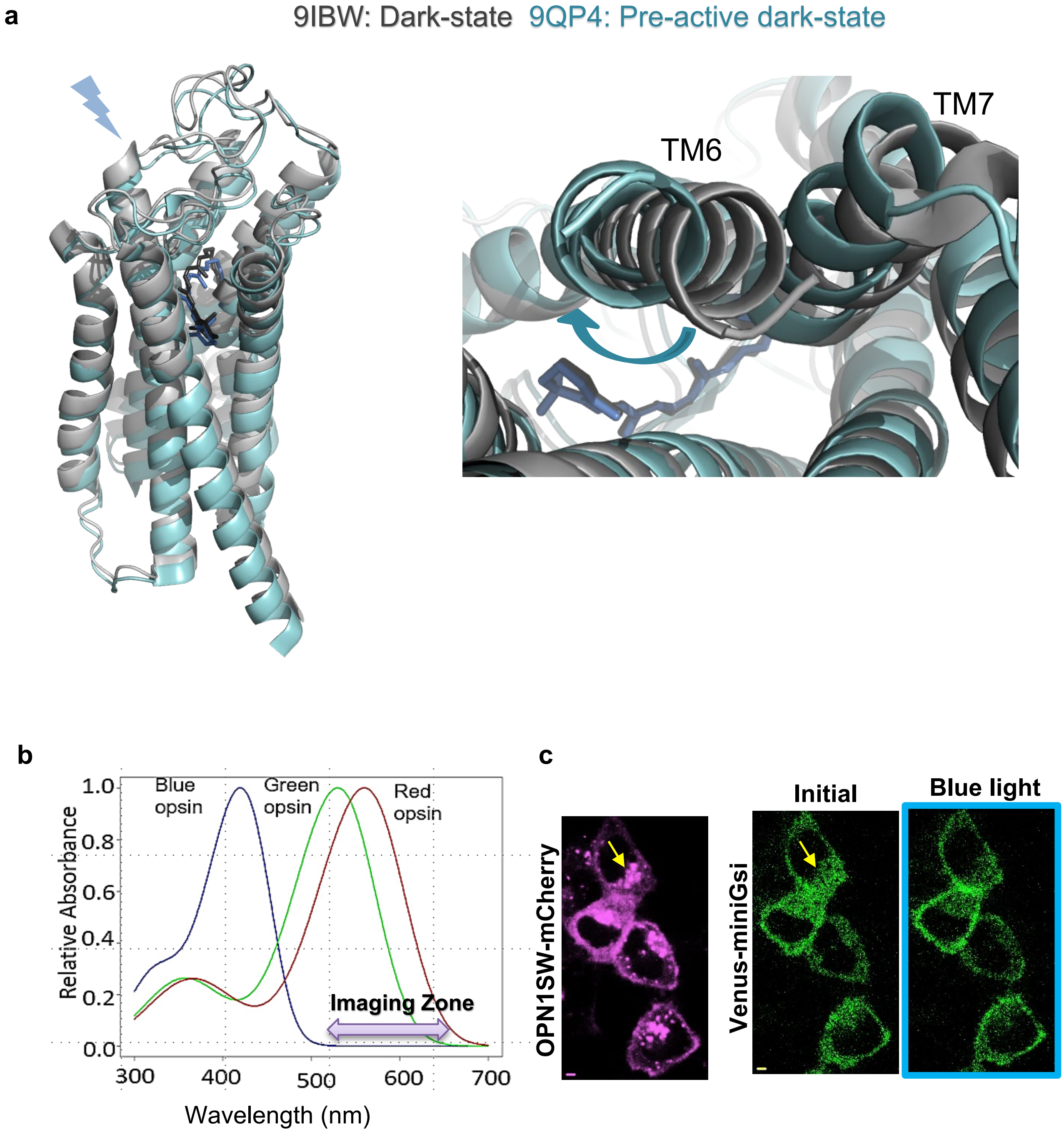


a
9IBW: Dark-state
9QP4: Pre-active dark-state
TM6
TM7
b
Blue opsin
Green opsin
Red opsin
Imaging Zone
Relative Absorbance
1.0
0.8
0.6
0.4
0.2
0.0
300
400
500
600
700
Wavelength (nm)
c
OPN1SW-mCherry
Venus-miniGsi
Initial
Blue light

**Supplementary Figure 3. Structural and functional properties of OPN1SW that led to its development as an endomembrane optogenetic GPCR. a** Dark-state (9IBW) and pre-active dark-state (9QP4) human OPN1SW showing initiation of retinal isomerization, leading to the large structural changes in the protein, specifically the movement of TM6 and TM7 apart. The chromophore view illustrates that the retinal Schiff base isomerization from 11-cis to all-trans occurs upon photon absorption. **b** The graph illustrates the relative action spectra of Human cone pigments generated using Govardovskii’s template (2000). OPN1SW has little or no spectral overlap with medium (green) or long (red) wavelength-sensitive opsins, indicating the red and green color regions (imaging zone) for detecting activation and inactivation dynamics of blue cone opsin. **c** OPN1SW-mCherry-expressing HeLa cells (incubated with 11-cis retinal) with PM-EM opsin distribution showed no Venus-miniGsi sensor recruitment to the EM upon blue light exposure; however, the sensor showed PM recruitment. n $\geq 3$ independent experiments. Yellow arrow: likely inactive OPN1SW at the EM. cell. Scale bar, 5 μm.

### Figure S4

**a**

| **SWS1** | **N-terminus** | | | | | | | | | | | | | | | | **C-terminus** | | | | | | | | | | |
|---|---|---|---|---|---|---|---|---|---|---|---|---|---|---|---|---|---|---|---|---|---|---|---|---|---|---|---|
| | | | | * | * | | | * | * | * | | * | * | * | * | | * | | * | * | * | * | * | * | | | * |
| ***Alouatta palliata*** | M | S | K | M | S | E | E | E | E | F | Y | L | F | K | N | ---- | K | A | M | T | D | E | S | D | L | S | S |
| ***Cebus imitator*** | M | S | K | M | S | E | E | E | E | F | Y | L | F | K | N | ---- | K | A | M | T | D | E | S | D | I | S | S |
| ***Cebus olivaceus*** | M | R | K | M | S | E | E | E | E | F | Y | L | F | K | N | ---- | K | A | M | T | D | E | S | D | I | S | S |
| ***Chlorocebus sabaeus*** | M | R | K | M | S | E | E | E | E | F | Y | L | F | K | N | ---- | K | A | M | T | D | E | S | D | I | S | S |
| ***Gorilla gorilla gorilla*** | M | R | K | M | S | E | - | E | E | F | Y | L | F | K | N | ---- | K | A | M | T | D | E | S | D | T | C | S |
| ***Homo sapiens*** **OPN1SW** | - | - | - | M | S | E | - | E | E | F | Y | L | F | K | N | ---- | K | A | M | T | D | E | S | D | T | C | S |
| ***Hylobates moloch*** | M | R | K | M | S | E | E | E | E | F | Y | L | F | K | N | ---- | K | A | M | T | D | E | S | D | I | S | S |
| ***Macaca fascicularis*** | M | R | K | M | S | D | - | E | E | F | Y | L | F | K | N | ---- | K | A | M | T | D | E | S | D | T | C | S |
| ***Macaca mulatta*** | M | R | K | M | S | D | - | E | E | F | Y | L | F | K | N | ---- | K | T | M | T | D | E | S | D | T | C | S |
| ***Mandrillus leucophaeus*** | M | R | K | M | S | E | E | E | E | F | F | L | F | K | N | ---- | K | A | M | T | D | E | S | D | I | S | S |
| ***Nomascus leucogenys*** | M | R | K | M | S | E | - | E | E | F | Y | L | F | K | N | ---- | K | A | M | T | D | E | S | D | T | C | S |
| ***Pan troglodytes*** | M | R | K | M | S | E | D | E | E | F | Y | L | F | K | N | ---- | K | A | M | T | D | E | S | D | I | S | S |
| ***Papio anubis*** | M | R | K | M | S | E | E | E | E | F | Y | L | F | K | N | ---- | K | A | M | T | D | E | S | D | I | S | S |
| ***Piliocolobus tephrosceles*** | M | R | K | M | S | E | E | E | E | F | Y | L | F | K | N | ---- | K | A | M | T | D | E | S | D | I | S | S |
| ***Pongo abelii*** | M | S | K | M | S | E | E | E | E | F | Y | L | F | K | N | ---- | K | A | M | T | D | E | S | D | I | S | S |
| ***Pygathrix nigripes*** | M | R | K | M | S | E | E | E | E | F | Y | L | F | K | N | ---- | K | A | M | T | D | E | S | D | I | S | S |
| ***Rhinopithecus roxellana*** | M | R | K | M | S | D | - | E | E | F | Y | L | F | K | N | ---- | K | A | M | T | D | E | S | D | T | C | S |

**b**

**EM Trapped non-functional OPN1SW**

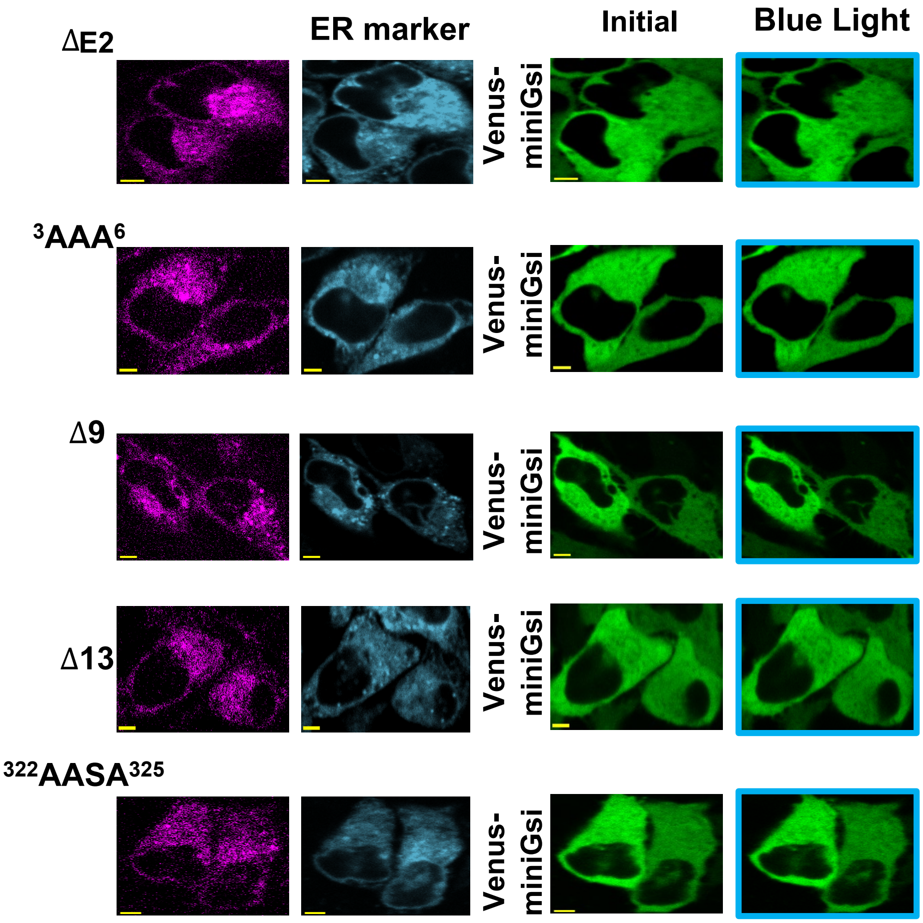

**Supplementary Figure 4. Population analysis of conserved C-terminal and N-terminal acidic motifs in OPN1SW mutants that progressively shift trafficking from the PM to EMs and alter OPN1SW function.**
**a** Multi-species sequence alignment of the short-wavelength opsin (SWS1) N-terminal and C-terminal regions reveals a block of conserved acidic residues at the N-terminus and C-terminus. The human OPN1SW sequence (highlighted) contains two prominent acidic clusters in the N-terminal region (colored red) and a highly conserved C-terminal acidic motif (right panel). These conserved features suggest evolutionary pressure to maintain trafficking signals important for receptor localization. **b** The functionality test of EM-trapped OPN1SW di-acidic motif mutants with Venus-miniGsi and CFP-KDEL, an ER marker, reveals an ER-trapped, signaling-incompetent receptor population. n $\geq 3$ independent experiments. Scale bar, 5 μm.

### Figure S5

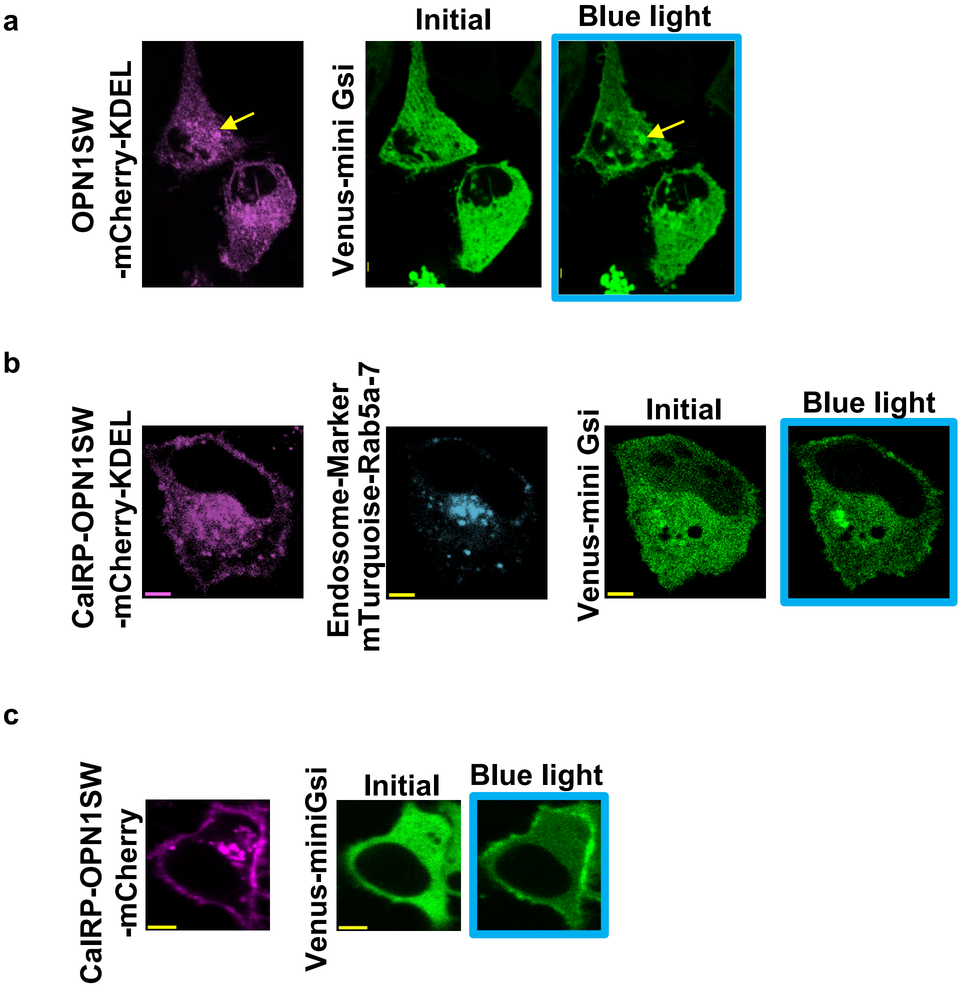

a
OPN1SW
-mCherry-KDEL
Venus-mini Gsi
Initial
Blue light
b
CaIRP-OPN1SW
-mCherry-KDEL
Endosome-Marker
mTurquoise-Rab5a-7
Venus-mini Gsi
Initial
Blue light
c
CaIRP-OPN1SW
-mCherry
Venus-miniGsi
Initial
Blue light

**Supplementary Figure 5. Functional characterization of EM-targeted OPN1SW variants generated during endoBlue development.** **a** HeLa cells expressing OPN1SW–mCherry–KDEL and co-expressing the Venus-mini-Gsi sensor show minor recruitment to the EMs, indicated by the yellow arrow (providing the first evidence that OPN1SW at the ER becomes active), demonstrating a lack of an activatable receptor pool at the ER ($N = 30$). **b** Co-localization analysis of the active ER receptor pool of OPN1SW–mCherry–KDEL with the endosomal marker mTurquoise-Rab5a-7 shows no overlap, confirming it is not localized to endosomes. Similarly, no receptor activation is detected at the ER. $n \geq 3$ independent experiments. **c** HeLa cells expressing N-terminal CalRP-modified OPN1SW for ER expression showed a phenotype similar to WT-OPN1SW, underscoring the need for further receptor optimization. Scale bar, 5 μm.

### Figure S6

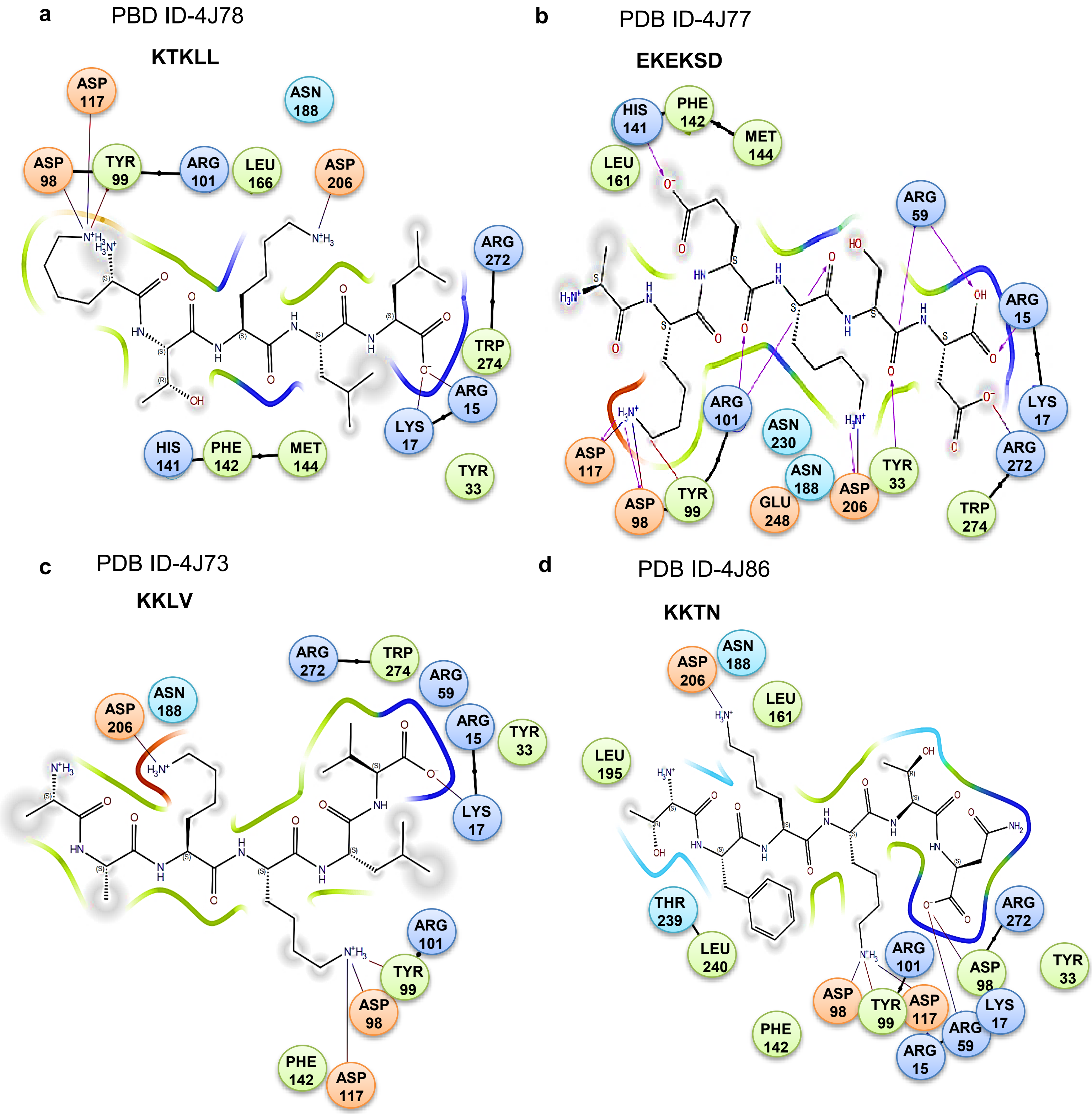

a
PBD ID-4J78
KTKLL
ASP 117
ASN 188
ASP 98
TYR 99
ARG 101
LEU 166
ASP 206
ARG 272
TRP 274
ARG 15
LYS 17
HIS 141
PHE 142
MET 144
TYR 33
b
PDB ID-4J77
EKEKSD
HIS 141
PHE 142
MET 144
LEU 161
ARG 59
ARG 15
LYS 17
ARG 101
ASN 230
ASN 188
GLU 248
ASP 206
TYR 33
ARG 272
TRP 274
ASP 117
ASP 98
TYR 99
c
PDB ID-4J73
KKLV
ARG 272
TRP 274
ARG 59
ARG 15
TYR 33
LYS 17
ASP 206
ASN 188
ARG 101
TYR 99
ASP 98
ASP 117
PHE 142
d
PDB ID-4J86
KKTN
ASP 206
ASN 188
LEU 161
LEU 195
THR 239
LEU 240
PHE 142
ASP 98
TYR 99
ARG 101
ASP 117
ARG 15
ARG 59
LYS 17
ASP 98
ARG 272
TYR 33

**Supplementary Figure 6. Interaction profiles of COPI subunits with KXKXX and KXKX ER retention motifs. a** PDB ID 4J78 with KTKLL; **b** PDB ID 4J77 with EKEKSD peptide; **c** PDB ID 4J73 with KKLV peptide; **d** PDB ID 4J86 with KKTN peptide. A purple dashed arrow pointing toward the electron donor represents hydrogen-bond interactions with residues. A red line represents the π-cation interactions. A gradient of blue and red lines represents Salt bridges. Nearby residues are shown as ovals, colored according to their properties (polar residues in cyan, non-polar in green, positively charged in blue, and negatively charged in orange). In all analyzed structures, Asp98 and Tyr99 on the COPZ subunit emerged as critical residues involved in the interactions. Specifically, these residues interact with the terminal Lys residues in the KXKXX and KKXX motifs. A π-cation interaction is consistently observed between the aromatic ring of Tyr99 and the positively charged ε-amino group of Lys. Asp98 and Asp117 form stable salt bridges with these basic residues, thereby reinforcing the electrostatic complementarity. Within the binding cavity, Tyr206 also contributes to recognition through weaker hydrogen bonding with secondary Lys side chains, suggesting a modulatory role in binding affinity. Among the motifs evaluated, the EKEKSD motif demonstrates the highest binding affinity for the COPI subunits, indicating its potential as a robust scaffold for motif optimization. Supplementary Table 9.

### Figure S7

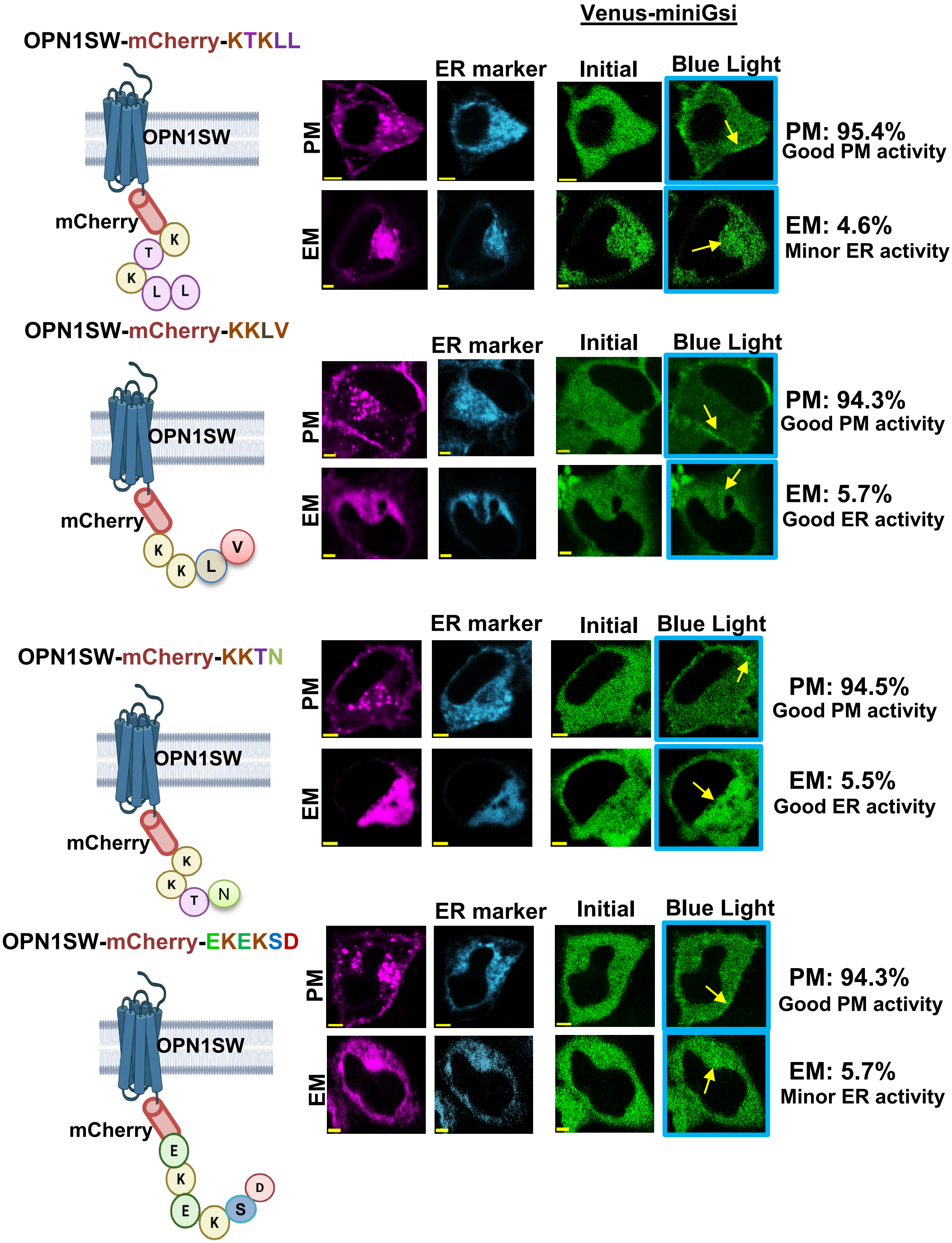

Venus-miniGsi
OPN1SW-mCherry-KTKLL
OPN1SW
mCherry
K
T
K
L
L
ER marker
Initial
Blue Light
PM
EM
PM: 95.4%
Good PM activity
EM: 4.6%
Minor ER activity
OPN1SW-mCherry-KKLV
OPN1SW
mCherry
K
K
L
V
ER marker
Initial
Blue Light
PM
EM
PM: 94.3%
Good PM activity
EM: 5.7%
Good ER activity
OPN1SW-mCherry-KKTN
OPN1SW
mCherry
K
K
T
N
ER marker
Initial
Blue Light
PM
EM
PM: 94.5%
Good PM activity
EM: 5.5%
Good ER activity
OPN1SW-mCherry-EKEKSD
OPN1SW
mCherry
E
K
E
K
S
D
ER marker
Initial
Blue Light
PM
EM
PM: 94.3%
Good PM activity
EM: 5.7%
Minor ER activity

**Supplementary Figure 7. COPI-interacting motifs redirect trafficking and localization of the modified OPN1SW variants.** The OPN1SW-mCherry variants, engineered at the C-terminus by adding previously characterized di-Lys motifs KTKLL, KKLV, KKTN, and EKEKSD, were co-expressed in HeLa cells with the ER marker and Venus-miniGsi sensor. All variants exhibited the same receptor distribution pattern: localized to both the PM and EMs, with a lower percentage of the population co-localized with the ER marker (overlay images). Venus–miniGsi sensor distribution before and after blue light exposure shows the receptor activity on the PM and endomembranes. Cells with a functional opsin population at the endomembranes for all variants were $< 6\%$ of the total: KTKLL ($4.6 \pm 1\%$, $n = 105$), KKLV ($5.7 \pm 1\%$, $n = 65$), KKTN ($5.5 \pm 1\%$, $n = 77$), and EKEKSD ($5.7 \pm 1.4\%$, $n = 80$). $n \geq 3$ independent experiments. Scale bar, 5 µm.

### Figure S8

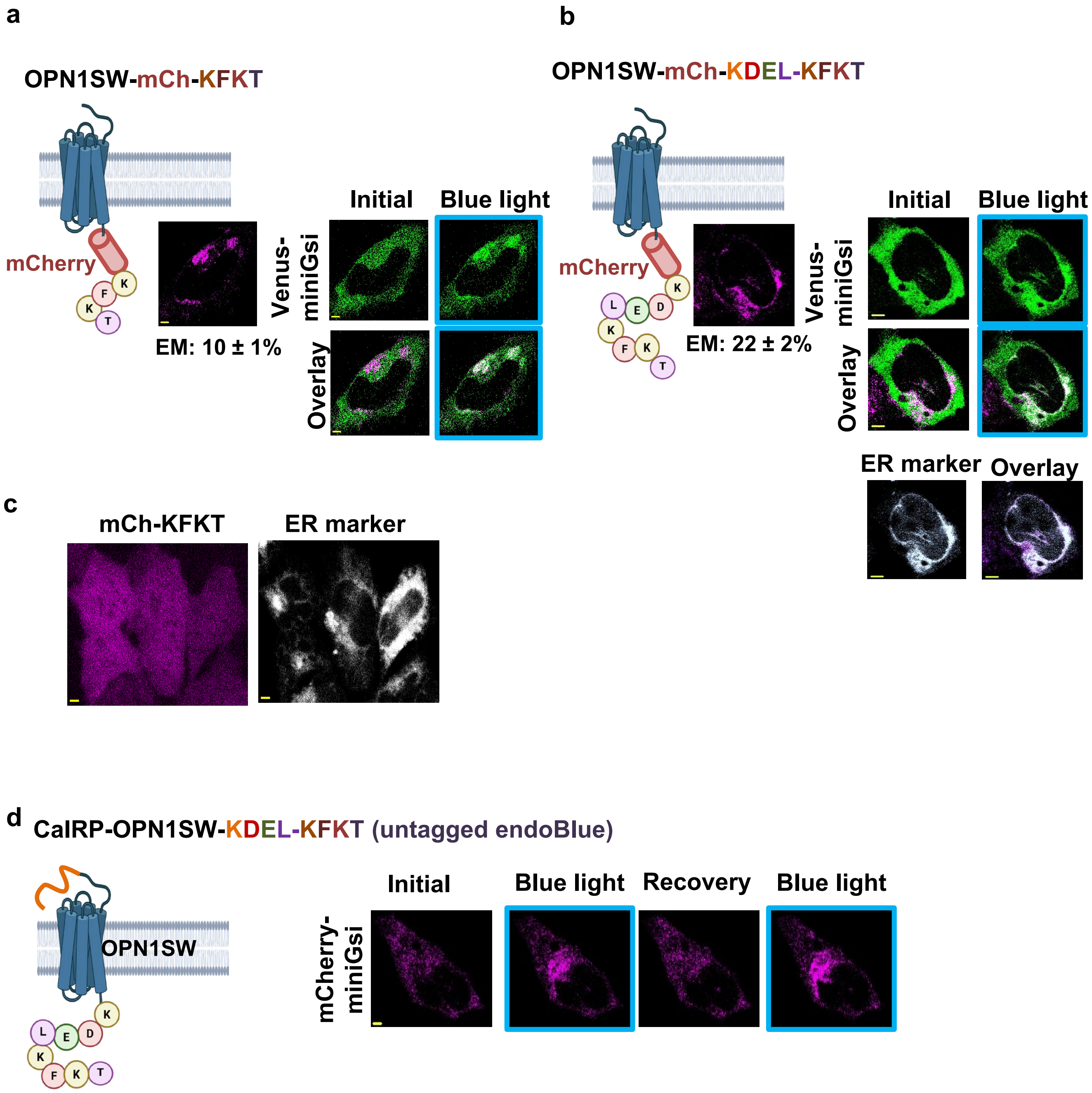


a
OPN1SW-mCh-KFKT
mCherry
K
F
K
T
EM: 10 ± 1%
Initial
Blue light
Venus-miniGsi
Overlay
b
OPN1SW-mCh-KDEL-KFKT
mCherry
K
D
E
L
K
F
K
T
EM: 22 ± 2%
Initial
Blue light
Venus-miniGsi
Overlay
ER marker
Overlay
c
mCh-KFKT
ER marker
d
CalRP-OPN1SW-KDEL-KFKT (untagged endoBlue)
OPN1SW
K
D
E
L
K
F
K
T
Initial
Blue light
Recovery
Blue light
mCherry-miniGsi

**Supplementary Figure 8. Addition of C-terminal KFKT motifs to OPN1SW progressively shifts trafficking of functional variants from the PM to endomembranes.** **a** HeLa cells expressing OPN1SW-mCherry-KFKT exhibited ER-exclusive NN-like opsin distribution with a high percentage of activatable OPN1SW (10%), compared with other di-Lys motifs. **b** Extending the C-terminal motif from KDEL to KDEL-KFKT, which incorporates a di-Lys ER-retrieval signal, further increases the percentage of cells with ER-exclusive opsin localization (~20%). Blue-light stimulation induces pronounced ER recruitment of Venus-miniGsi, corresponding to activation of the ER-localized receptor population. ER localization was confirmed by expressing the ER marker. **c** Cytosolic expression of mCherry-KFKT, compared with the ER marker in HeLa cells, indicates that our strategy for directing opsins to endomembranes applies only to transmembrane proteins**.** **d** The mCherry-removed endoBlue was expressed in HeLa cells with the mCherry-miniGsi sensor and tested for its reversible activation. Sensor-reversible PM recruitment for WT OPN1SW and ER recruitment for endoBlue were observed. $n \geq 3$ independent experiments. Scale bar, 5 µm.

### Figure S9

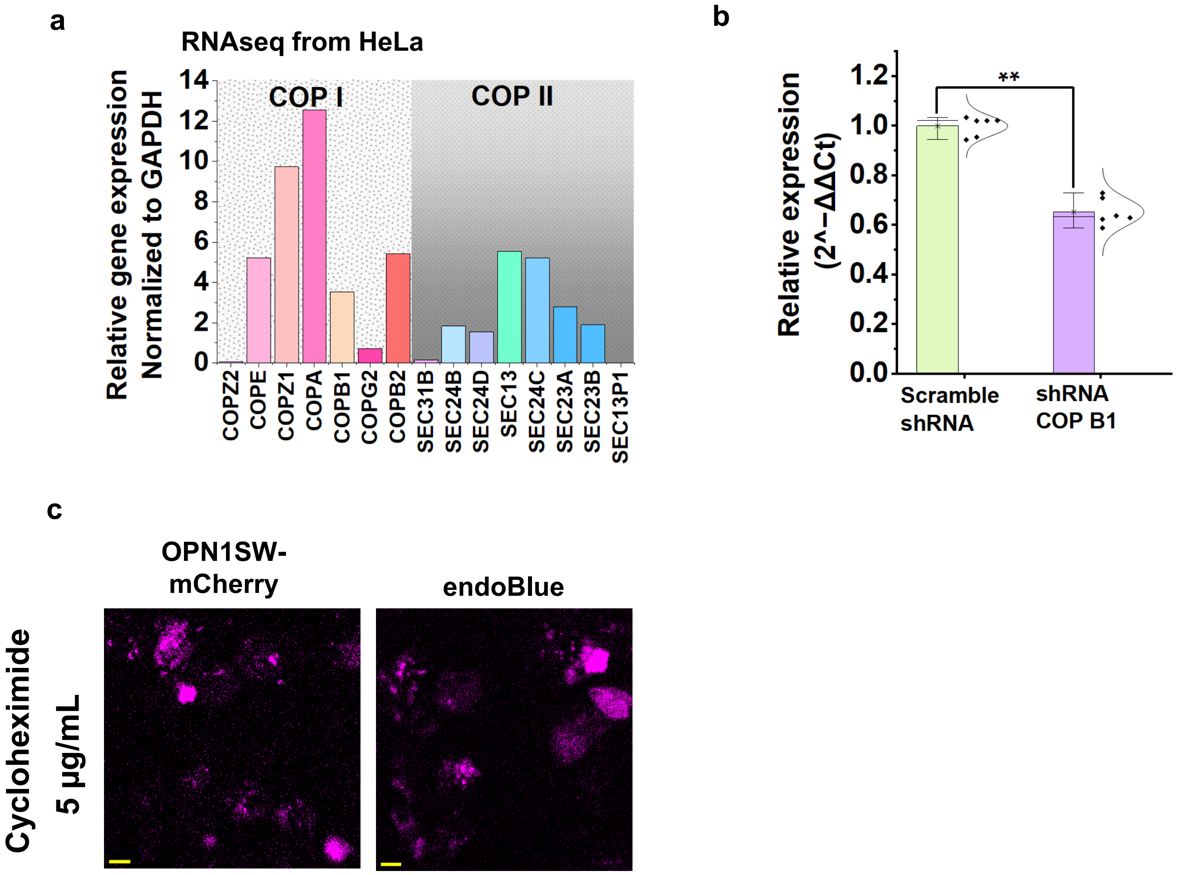



**Supplementary Figure 9.** The shRNA-mediated knockdown of COPB1 mRNA in HeLa cells. **a** RNA-seq data, normalized to GAPDH, show substantial COPI and COPII expression in HeLa cells, indicating the feasibility of potential involvement in endoBlue trafficking. **b** Bar plot of fold changes in COPBI in HeLa cells transfected with COPB1 shRNA-I (TRCN0000380811) or scrambled shRNA, after 48 h of expression. Expression was normalized to GAPDH and shown relative to the scrambled control using the $2^{-\Delta\Delta Ct}$ method ($**P < 0.05$) from 2 independent experiments (Supplementary Table13). **c** HeLa cells expressing OPN1SW and endoBlue were treated with cyohexamide, resulting in EM fluorescence accumulation. Values are the mean ± SD.

### Figure S10

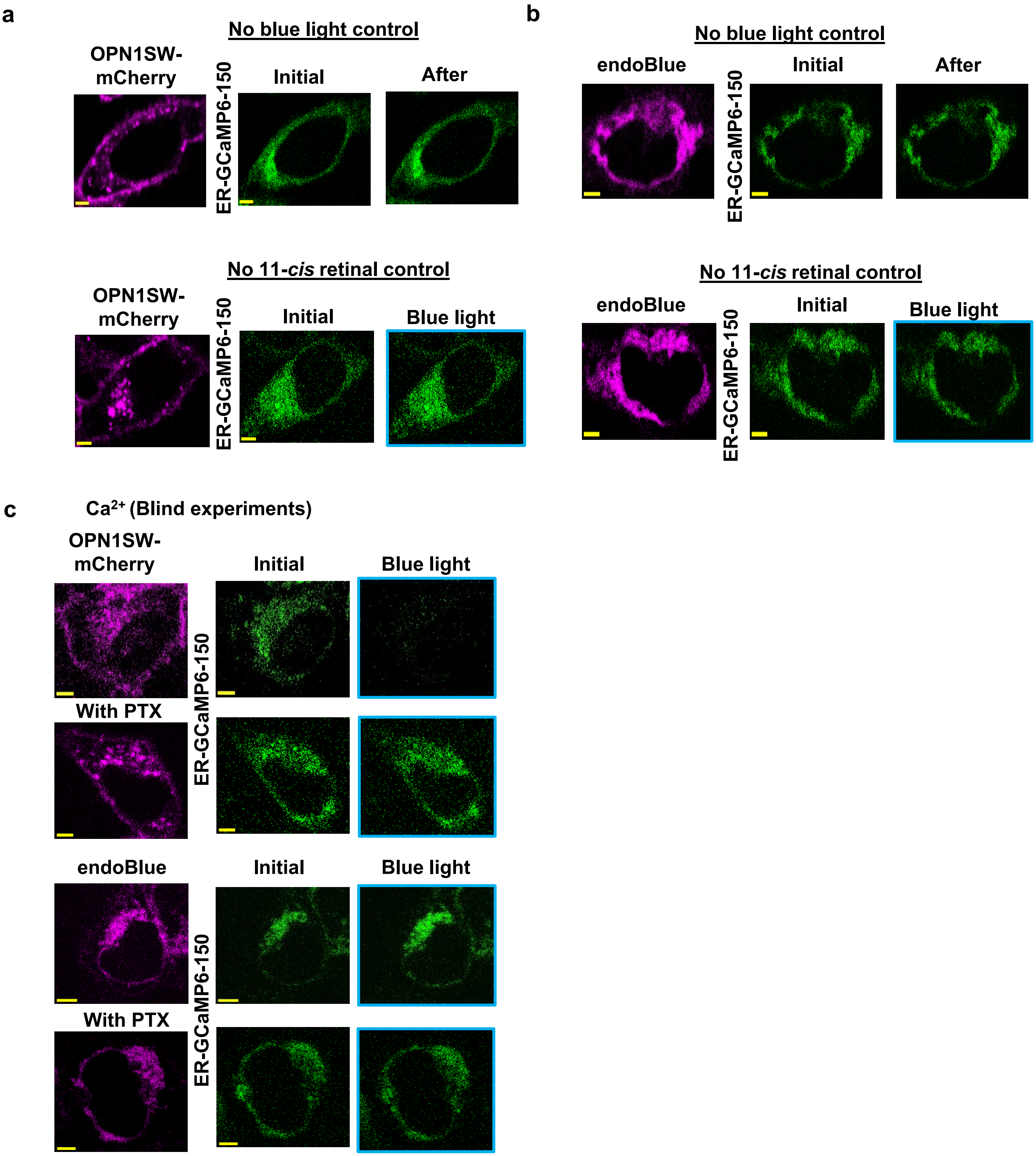

a
No blue light control
OPN1SW-mCherry
ER-GCaMP6-150
Initial
After
No 11-*cis* retinal control
OPN1SW-mCherry
ER-GCaMP6-150
Initial
Blue light
b
No blue light control
endoBlue
ER-GCaMP6-150
Initial
After
No 11-*cis* retinal control
endoBlue
ER-GCaMP6-150
Initial
Blue light
c
$Ca^{2+}$ (Blind experiments)
OPN1SW-mCherry
Initial
Blue light
With PTX
ER-GCaMP6-150
endoBlue
Initial
Blue light
With PTX
ER-GCaMP6-150

**Supplementary Figure 10. Controls to show that ER endoBlue activation induces an increase in ER calcium.**

**a** HeLa cells expressing OPN1SW and the ER-Gcamp6-150 sensor show no response under control conditions: no 11-cis-retinal and no blue light exposure. **b** HeLa cells expressing endoBlue and the ER-Gcamp6-150 sensor show no change in ER calcium levels under control conditions: no 11-cis-retinal and no blue light exposure. **c** Blind experiment data for ER $Ca^{2+}$ response for WT OPN1SW activation and endoBlue activation with Blue light exposure confirmed OPN1SW-mediated ER $Ca^{2+}$ loss and endoBlue-mediated ER $Ca^{2+}$ gain. Scale bar, 5 µm. ER $Ca^{2+}$; $n \geq 3$ independent experiments.

**Supplementary Table1: Nonlinear Curve Fit (Hill1) statistics for time-dependent NE ligand entry and EM receptor pool activation.**

| **Parameters** | | | | | | |
|---|---|---|---|---|---|---|
| | | **Value** | **Standard Error** | **t-Value** | **Prob>\|t\|** | **Dependency** |
| Mean $F_{EM}/F_{Cyto}$ | START | 0.98787 | 0.02027 | 48.72747 | 4.20899E-4 | 0.75403 |
| | END | 1.70775 | 0.02274 | 75.08894 | 1.7731E-4 | 0.82134 |
| | k | 5.82367 | 0.31844 | 18.28819 | 0.00298 | 0.70612 |
| | n | 1.91943 | 0.2273 | 8.44457 | 0.01373 | 0.79495 |
| | EC50 | 5.82367 | 0.31844 | | | |
| Reduced Chi-sqr = 1.82271292905E-4 | | | | | | |
| COD(R^2) = 0.99916982414801 | | | | | | |
| Iterations Performed = 2 | | | | | | |
| Total Iterations in Session = 2 | | | | | | |
| Fit converged. Chi-Sqr tolerance value of 1E-9 was reached. | | | | | | |
| Standard Error was scaled with the square root of reduced Chi-Sqr. | | | | | | |
| EC10, EC20, EC50, EC80, EC90 are derived parameter(s). | | | | | | |

| **Statistics** | |
|---|---|
| | **B** |
| Number of Points | 6 |
| Degrees of Freedom | 2 |
| Reduced Chi-Sqr | 1.82271E-4 |
| Residual Sum of Squares | 3.64543E-4 |
| R-Square (COD) | 0.99917 |
| Adj. R-Square | 0.99792 |
| Fit Status | Succeeded(100) |
| Fit Status Code : | |
| 100 : Fit converged. Chi-Sqr tolerance value of 1E-9 was reached. | |

**Supplementary Table2-A: One-way ANOVA statistics for the time-dependent increase in the EM/cytosol ratio of Venus miniGsi in PM-EM cells after extracellular ligand removal by washing.**

| Descriptive Statistics | | | | |
|---|---|---|---|---|
| | N Analysis | Mean | Standard Deviation | SE of Mean |
| Cells incubated with NE for 3 min | 17 | 1.15147 | 0.10417 | 0.02527 |
| Cells incubated with NE for 6 min | 13 | 1.3508 | 0.1575 | 0.04368 |
| Cells incubated with NE for 15 min | 13 | 1.61666 | 0.20803 | 0.0577 |
| Cells incubated with NE for 30 min | 13 | 1.67313 | 0.19747 | 0.05477 |

**Supplementary Table2-B:**

| Overall ANOVA | | | | | |
|---|---|---|---|---|---|
| | DF | Sum of Squares | Mean Square | F value | Prob>F |
| Model | 3 | 2.62128 | 0.87376 | 31.15096 | <0.0001 |
| Error | 52 | 1.45856 | 0.02805 | | |
| Total | 55 | 4.07984 | | | |

Null Hypothesis: The means of all levels are equal.
Alternative Hypothesis: The means of one or more levels are different.
At the 0.05 level, the population means are significantly different.

**Supplementary Table3-A: One-way ANOVA statistics for the time-dependent increase in the EM/cytosol ratio of Venus miniGsi in PM-EM cells after incubation for 3 and 6 minutes and then extracellular ligand removal by washing.**

| Descriptive Statistics | | | | |
|---|---|---|---|---|
| | N Analysis | Mean | Standard Deviation | SE of Mean |
| Cells incubated with NE for 3 min | 17 | 1.1397 | 0.09398 | 0.02279 |
| Cells incubated with NE for 6 min | 13 | 1.3508 | 0.1575 | 0.04368 |

**Supplementary Table3-B:**

| Overall ANOVA | | | | | |
|---|---|---|---|---|---|
| | DF | Sum of Squares | Mean Square | F value | Prob>F |
| Model | 1 | 0.32827 | 0.32827 | 20.93733 | <0.0001 |
| Error | 28 | 0.439 | 0.01568 | | |
| Total | 29 | 0.76727 | | | |

Null Hypothesis: The means of all levels are equal.
Alternative Hypothesis: The means of one or more levels are different.
At the 0.05 level, the population means are significantly different.

**Supplementary Table4-A: One-way ANOVA statistics time-dependent increase in the EM/cytosol ratio of Venus miniGsi in PM-EM cells after incubation for 6 and 15 minutes and then extracellular ligand removal by washing.**

| Descriptive Statistics | | | | |
| --- | --- | --- | --- | --- |
| | N Analysis | Mean | Standard Deviation | SE of Mean |
| Cells incubated with NE for 6 min | 13 | 1.3508 | 0.1575 | 0.04368 |
| Cells incubated with NE for 15 min | 13 | 1.61666 | 0.20803 | 0.0577 |

**Supplementary Table4-B:**

| Overall ANOVA | | | | | |
| --- | --- | --- | --- | --- | --- |
| | DF | Sum of Squares | Mean Square | F value | Prob>F |
| Model | 1 | 0.45943 | 0.45943 | 13.49637 | 0.0012 |
| Error | 24 | 0.81699 | 0.03404 | | |
| Total | 25 | 1.27642 | | | |

Null Hypothesis: The means of all levels are equal.
Alternative Hypothesis: The means of one or more levels are different.
At the 0.05 level, the population means are significantly different.

**Supplementary Table5-A: One-way ANOVA statistics time-dependent increase in the EM/cytosol ratio of Venus miniGsi in PM-EM cells after incubation for 6 and 30 minutes and then extracellular ligand removal by washing.**

| Descriptive Statistics | | | | | |
|---|---|---|---|---|---|
| | N Analysis | | Mean | Standard Deviation | SE of Mean |
| Cells incubated with NE for 6 min | 6 | 13 | 1.3508 | 0.1575 | 0.04368 |
| Cells incubated with NE for 30 min | 30 | 13 | 1.67313 | 0.19747 | 0.05477 |

**Supplementary Table5-B:**

| Overall ANOVA | | | | | |
|---|---|---|---|---|---|
| | DF | Sum of Squares | Mean Square | F value | Prob>F |
| Model | 1 | 0.67536 | 0.67536 | 21.17038 | 1.14508E-4 |
| Error | 24 | 0.76563 | 0.0319 | | |
| Total | 25 | 1.44099 | | | |

Null Hypothesis: The means of all levels are equal.
Alternative Hypothesis: The means of one or more levels are different.
At the 0.05 level, the population means are significantly different.

**Supplementary Table 6-a: One-way ANOVA statistics time-dependent increase in the EM/cytosol ratio of Venus miniGsi in PM-EM cells after incubation for 15 and 30 minutes and then extracellular ligand removal by washing**.

| Descriptive Statistics | | | | | |
| --- | --- | --- | --- | --- | --- |
| | N Analysis | | Mean | Standard Deviation | SE of Mean |
| Cells incubated with NE for 15 min | 15 | 13 | 1.61666 | 0.20803 | 0.0577 |
| Cells incubated with NE for 30 min | 30 | 13 | 1.67313 | 0.19747 | 0.05477 |

**Supplementary Table 6-b:**

| Overall ANOVA | | | | | |
| --- | --- | --- | --- | --- | --- |
| | DF | Sum of Squares | Mean Square | F value | Prob>F |
| Model | 1 | 0.02073 | 0.02073 | 0.50401 | 0.48459 |
| Error | 24 | 0.98726 | 0.04114 | | |
| Total | 25 | 1.00799 | | | |

Null Hypothesis: The means of all levels are equal.
Alternative Hypothesis: The means of one or more levels are different.
At the 0.05 level, the population means are not significantly different.

**Supplementary Table 7-a: One-way ANOVA statistics time-dependent increase in the EM/cytosol ratio of Venus miniGsi in PM-EM cells after incubation for 3, 15, and 30 minutes and then extracellular ligand removal by washing.**

| Descriptive Statistics | | | | | |
|---|---|---|---|---|---|
| | N Analysis | | Mean | Standard Deviation | SE of Mean |
| Cells incubated with NE for 3 min | 17 | 0 | 1.1397 | 0.09398 | 0.02279 |
| Cells incubated with NE for 15 min | 13 | 4 | 1.61666 | 0.20803 | 0.0577 |
| Cells incubated with NE for 30 min | 13 | 4 | 1.67313 | 0.19747 | 0.05477 |

**Supplementary Table 7-b:**

| Overall ANOVA | | | | | |
|---|---|---|---|---|---|
| | DF | Sum of Squares | Mean Square | F value | Prob>F |
| Model | 2 | 2.64418 | 1.32209 | 46.85858 | <0.0001 |
| Error | 40 | 1.12858 | 0.02821 | | |
| Total | 42 | 3.77275 | | | |

Null Hypothesis: The means of all levels are equal.
Alternative Hypothesis: The means of one or more levels are different.
At the 0.05 level, the population means are significantly different.

**Supplementary Table 8-a: One-way ANOVA statistics for Venus-miniGsi recruitment to PM of α2AR primarily on the PM (PM-cells and both PM and EM receptor pools (PM-EM cells).**

| Descriptive Statistics | | | | |
| --- | --- | --- | --- | --- |
| | N Analysis | Mean | Standard Deviation | SE of Mean |
| PM only | 20 | 0 | 6.9 | 1.83246 |
| PM of PM + EM cells | 20 | 0 | 20.25 | 3.93199 |
| EM of PM + EM cells | 20 | 0 | 677.55 | 82.85083 |

**Supplementary Table 8-b:**

| Overall ANOVA | | | | | |
| --- | --- | --- | --- | --- | --- |
| | DF | Sum of Squares | Mean Square | F value | Prob>F |
| Model | 2 | 5879952.9 | 2939976.45 | 1281.39302 | <0.0001 |
| Error | 57 | 130778.5 | 2294.35965 | | |
| Total | 59 | 6010731.4 | | | |

Null Hypothesis: The means of all levels are equal.
Alternative Hypothesis: The means of one or more levels are different.
At the 0.001 level, the population means are significantly different.

**Supplementary Table 9: The type and frequency comparison of bonding interactions of the known di-lysine motifs (KXKXX, KKXX) in Golgi and ER-resident proteins and novel KFKT motif (KXKX) with COPI.**

| Retention motif / Interaction | KTKLL<br>4J78 | KKTN<br>4J86 | EAKKLV<br>4J73 | EKEKSD<br>4J77 | KFKT (New)<br>- |
|---|---|---|---|---|---|
| π-Cation | 1 | 1 | 1 | 1 | **3** ⇐ |
| Salt bridges | 5 | 5 | 4 | 4 | 4 |
| H Bonds | 1 | 1 | 1 | 10 | 8 |
| EM localized | 4.6% | 5.5% | 5.7% | ~5.7% | ~10% |

**Supplementary Table 10-a: One-way ANOVA statistics for the light-induced increase in the EM/cytosol ratio of Venus miniGsi in cells expressing PM WT OPN1SW or endoBlue, with or without Dyngo-4a pretreatment.**

| Descriptive Statistics | | | | |
| --- | --- | --- | --- | --- |
| | N Analysis | Mean | Standard Deviation | SE of Mean |
| PM WT, without Dyngo | 26 | 1.53965 | 0.14129 | 0.02771 |
| PM WT, with Dyngo | 25 | 1.54908 | 0.19922 | 0.03984 |
| endoBlue, without Dyngo | 26 | 1.56635 | 0.15506 | 0.03041 |
| endoBlue, with Dyngo | 25 | 1.57199 | 0.15571 | 0.03114 |

**Supplementary Table 10-b:**

| Overall ANOVA | | | | | |
| --- | --- | --- | --- | --- | --- |
| | DF | Sum of Squares | Mean Square | F value | Prob>F |
| Model | 3 | 0.01727 | 0.00576 | 0.21415 | 0.88638 |
| Error | 98 | 2.63462 | 0.02688 | | |
| Total | 101 | 2.65189 | | | |

Null Hypothesis: The means of all levels are equal.
Alternative Hypothesis: The means of one or more levels are different.
At the 0.05 level, the population means are not significantly different.

**Supplementary Table 11-a: One-way ANOVA statistics for Venus-miniGsi recruitment to PM of OPN1SW expressed in HeLa cells transfected with COPB1 shRNA (I) (shRNA 375), COPB1 shRNA (II) (shRNA 811) or scrambled shRNA.**

| Descriptive Statistics | | | | |
| --- | --- | --- | --- | --- |
| | N Analysis | Mean | Standard Deviation | SE of Mean |
| scrambled shRNA | 30 | 0 | 1.44779 | 0.19094 |
| COPB1 shRNA (I) | 25 | 4 | 1.28228 | 0.17863 |
| COPB1 shRNA (II) | 25 | 4 | 1.18722 | 0.16753 |

**Supplementary Table 11-b:**

| Overall ANOVA | | | | | |
| --- | --- | --- | --- | --- | --- |
| | DF | Sum of Squares | Mean Square | F value | Prob>F |
| Model | 2 | 0.964 | 0.482 | 14.8652 | <0.0001 |
| Error | 77 | 2.49669 | 0.03242 | | |
| Total | 79 | 3.46069 | | | |

Null Hypothesis: The means of all levels are equal.
Alternative Hypothesis: The means of one or more levels are different.
At the 0.001 level, the population means are significantly different.

**Supplementary Table 12-a: One-way ANOVA statistics for Venus-miniGsi recruitment to the ER of endoBlue-expressing cells in HeLa cells transfected with scrambled shRNA.**

| Descriptive Statistics | | | | |
|---|---|---|---|---|
| | **N Analysis** | **N Missing** | **Mean** | **Standard Deviation** |
| ER/cyto Before | 18 | 0 | 0.90937 | 0.11603 |
| ER/cyto After Blue light | 18 | 0 | 1.29016 | 0.13438 |

**Supplementary Table 12-b:**

| Overall ANOVA | | | | | |
|---|---|---|---|---|---|
| | DF | Sum of Squares | Mean Square | F value | Prob>F |
| Model | 1 | 1.30504 | 1.30504 | 82.80651 | <0.0001 |
| Error | 34 | 0.53584 | 0.01576 | | |
| Total | 36 | 1.84088 | | | |

Null Hypothesis: The means of all levels are equal.
Alternative Hypothesis: The means of one or more levels are different.
At the 0.05 level, the population means are significantly different.

**Supplementary Table 13-a: One-way ANOVA analysis of shRNA-mediated knockdown of COPB1 mRNA in HeLa cells. Expression was normalized to GAPDH and is shown relative to scrambled control using the $2^{-\Delta\Delta Ct}$ method.**

| Overall ANOVA | | | | | |
|---|---|---|---|---|---|
| | **DF** | **Sum of Squares** | **Mean Square** | **F Value** | **Prob>F** |
| Model | 2 | 0.44523 | 0.22261 | 88.8325 | <0.0001 |
| Error | 15 | 0.03759 | 0.00251 | | |
| Total | 17 | 0.48282 | | | |

**Supplementary Table 13-b:**

| Descriptive Statistics | | | | | |
|---|---|---|---|---|---|
| | **N Analysis** | **N missing** | **Mean** | **Standard Deviation** | **SE of Mean** |
| Scrambled shRNA | 6 | 0 | 1.00065 | 0.03917 | 0.01599 |
| COPB1 shRNA I | 6 | 0 | 0.65418 | 0.05443 | 0.02222 |
| COPB1 shRNA II | 6 | 0 | 0.68155 | 0.05496 | 0.02244 |

Null Hypothesis: The means of all levels are equal.
Alternative Hypothesis: The means of one or more levels are different.
At the 0.05 level, the population means are significantly different.

**Supplementary Table 14-a: One-way ANOVA statistics for Venus-miniGsi recruitment and dissociation kinetics of the endoBlue-expressing ERs upon blue light exposure in 11-*cis* retinal-loaded cells.**

| Descriptive Statistics | | | | |
| --- | --- | --- | --- | --- |
| | N Analysis | Mean | Standard Deviation | SE of Mean |
| Activation | 12 | 3.62083 | 0.90744 | 0.26195 |
| Deactivation | 12 | 5.24583 | 1.7805 | 0.51399 |

**Supplementary Table 14-b:**

| Overall ANOVA | | | | | |
| --- | --- | --- | --- | --- | --- |
| | DF | Sum of Squares | Mean Square | F value | Prob>F |
| Model | 1 | 15.84375 | 15.84375 | 7.93454 | 0.01004 |
| Error | 22 | 43.92978 | 1.99681 | | |
| Total | 23 | 59.77353 | | | |

Null Hypothesis: The means of all levels are equal.
Alternative Hypothesis: The means of one or more levels are different.
At the 0.05 level, the population means are significantly different.

**Supplementary Table 15-a: One-way ANOVA statistics for OPN1SW and endoBlue-mediated ER $Ca^{2+}$ dynamics with and without PTX, along with no blue light and no 11-cis-retinal control.**

| **Descriptive Statistics** | | | | | |
|---|---|---|---|---|---|
| | **N Analysis** | **N Missing** | **Mean** | **Standard Deviation** | **SE of Mean** |
| OPNSW1 | 15 | 0 | -84.77477 | 4.01255 | 1.03604 |
| OPN1SW + PTX | 24 | 0 | -0.50526 | 3.31361 | 0.67639 |
| endoBlue | 15 | 0 | 80.22011 | 11.1693 | 2.8839 |
| endoBlue+ PTX | 16 | 0 | 0.16377 | 3.7741 | 0.94352 |
| -Blue Light | 15 | 0 | 1.26817 | 5.5656 | 1.43703 |
| Retinal control | 15 | 0 | 0.84524 | 3.12713 | 0.80742 |

**Supplementary Table 15-b:**

| Overall ANOVA | | | | | |
|---|---|---|---|---|---|
| | **DF** | **Sum of Squares** | **Mean Square** | **F Value** | **Prob>F** |
| Model | 5 | 204350.55142 | 40870.11028 | 1276.88641 | <0.0001 |
| Error | 94 | 3008.7174 | 32.00763 | | |
| Total | 99 | 207359.26883 | | | |

Null Hypothesis: The means of all levels are equal.
Alternative Hypothesis: The means of one or more levels are different.
At the 0.05 level, the population means are significantly different.

**Supplementary Table 16-a: One-way ANOVA statistics for OPN1SW-mediated PKA inhibition measured using -erExRai-AKAR2 sensor with and without PTX.**

| **Descriptive Statistics** | | | | | |
|---|---|---|---|---|---|
| | **N Analysis** | **N Missing** | **Mean** | **Standard Deviation** | **SE of Mean** |
| OPN1SW | 14 | 1 | 19.87666 | 6.16384 | 1.64736 |
| OPN1SW + PTX | 11 | 4 | 1.04605 | 0.3518 | 0.10607 |

**Supplementary Table 16-b:**

| Overall ANOVA | | | | | |
|---|---|---|---|---|---|
| | **DF** | **Sum of Squares** | **Mean Square** | **F Value** | **Prob>F** |
| Model | 1 | 2184.28588 | 2184.28588 | 101.46227 | <0.0001 |
| Error | 23 | 495.14537 | 21.52806 | | |
| Total | 24 | 2679.43125 | | | |

Null Hypothesis: The means of all levels are equal.
Alternative Hypothesis: The means of one or more levels are different.
At the 0.05 level, the population means are significantly different.

**Supplementary Table 17-a: One-way ANOVA statistics for endoblue-mediated PKA inhibition measured using -erExRai-AKAR2 sensor with and without PTX.**

| **Descriptive Statistics** | | | | | |
|---|---|---|---|---|---|
| | **N Analysis** | **N Missing** | **Mean** | **Standard Deviation** | **SE of Mean** |
| endoBlue | 15 | 0 | 22.32143 | 8.59756 | 2.21988 |
| endoBlue+PTX | 12 | 3 | 2.01844 | 1.78871 | 0.51636 |

**Supplementary Table 17-b:**

| Overall ANOVA | | | | | |
|---|---|---|---|---|---|
| | **DF** | **Sum of Squares** | **Mean Square** | **F Value** | **Prob>F** |
| Model | 1 | 2748.07467 | 2748.07467 | 64.20462 | <0.0001 |
| Error | 25 | 1070.04556 | 42.80182 | | |
| Total | 26 | 3818.12022 | | | |

Null Hypothesis: The means of all levels are equal.
Alternative Hypothesis: The means of one or more levels are different.
At the 0.05 level, the population means are significantly different.

**Supplementary Table 18-a: One-way ANOVA statistics of OPN1SW-mediated GFP-ERK2 nuclear translocation measured by nuclear-to-cytosol fold change with no blue light and no retinal controls.**

| **Descriptive Statistics** | | | | | |
|---|---|---|---|---|---|
| | **N Analysis** | **N Missing** | **Mean** | **Standard Deviation** | **SE of Mean** |
| No blue light | 12 | 0 | 0.98387 | 0.01848 | 0.00533 |
| No retinal | 12 | 0 | 1.01359 | 0.0376 | 0.01085 |
| OPNSW1 | 11 | 0 | 1.14582 | 0.07077 | 0.02134 |

**Supplementary Table 18-b:**

| Overall ANOVA | | | | | |
|---|---|---|---|---|---|
| | **DF** | **Sum of Squares** | **Mean Square** | **F Value** | **Prob>F** |
| Model | 2 | 0.16849 | 0.08425 | 38.85095 | <0.0001 |
| Error | 32 | 0.06939 | 0.00217 | | |
| Total | 34 | 0.23788 | | | |

Null Hypothesis: The means of all levels are equal.
Alternative Hypothesis: The means of one or more levels are different.
At the 0.05 level, the population means are significantly different.

**Supplementary Table 19-a: One-way ANOVA statistics of endoBlue-mediated GFP-ERK2 nuclear translocation measured by nuclear-to-cytosol fold change with no blue light and no retinal controls.**

| **Descriptive Statistics** | | | | | |
|---|---|---|---|---|---|
| | **N Analysis** | **N Missing** | **Mean** | **Standard Deviation** | **SE of Mean** |
| No Blue Light | 15 | 0 | 1.01321 | 0.05605 | 0.01447 |
| No retinal | 13 | 0 | 0.9825 | 0.07157 | 0.01985 |
| endoBlue | 11 | 0 | 1.34037 | 0.07683 | 0.02317 |

**Supplementary Table 19-b:**

| Overall ANOVA | | | | | |
|---|---|---|---|---|---|
| | **DF** | **Sum of Squares** | **Mean Square** | **F Value** | **Prob>F** |
| Model | 2 | 0.92717 | 0.46358 | 101.46702 | <0.0001 |
| Error | 36 | 0.16448 | 0.00457 | | |
| Total | 38 | 1.09164 | | | |

Null Hypothesis: The means of all levels are equal.
Alternative Hypothesis: The means of one or more levels are different.
At the 0.05 level, the population means are significantly different.
